# “SARM1 couples ferroptotic stress to axonal and neuronal destruction”

**DOI:** 10.64898/2026.12.07.771228

**Authors:** Anna C.J. Kalisvaart, Yingxin Chen, Paul Meraner, Michelle Shaffer, Elena Ivanova, Jaroslaw Aronowski, Vivek Swarup, Riki Kawaguchi, Brian Toh, Jennifer An, Yutaro Komuro, Jason D. Hinman, Daniel H. Geschwind, Craig E. Brown, Rajiv R. Ratan

**Affiliations:** Burke Neurological Institute, White Plains, NY, USA; Feil Family Brain and Mind Research Institute, Weill Cornell Medicine, NY, USA; School of Medical Sciences, University of Victoria, BC, Canada; Department of Neurology, SUNY Downstate Health Sciences University, NY, USA; Department of Neurology, McGovern Medical School, University of Texas Health Science Center at Houston, TX, USA; Department of Neurobiology and Behavior, Charlie Dunlop School of Biological Sciences, University of California Irvine, CA, USA; Center for Neurobehavioral Genetics, Semel Institute for Neuroscience and Human Behavior, David Geffen School of Medicine, University of California Los Angeles, CA, USA; Department of Neurology, David Geffen School of Medicine, University of California Los Angeles, CA, USA; Program in Neurogenetics, Department of Neurology, David Geffen School of Medicine, University of California Los Angeles, CA, USA; Center for Autism Research and Treatment, Semel Institute, David Geffen School of Medicine, University of California Los Angeles, CA, USA; Department of Human Genetics, David Geffen School of Medicine, University of California Los Angeles, CA, USA; Institute for Precision Health, University of California Los Angeles, CA, USA

## Abstract

The complex spatial architecture of neurons enables compartment-specific degeneration pathways within dendrites, cell bodies, and axons. However, whether ferroptosis engages distinct degenerative mechanisms within these compartments remains unknown. This question is central to intracerebral hemorrhage (ICH), a stroke subtype characterized by both ferroptotic injury and axonal degeneration. Here, we identify SARM1, the central executioner of programmed axon degeneration, as a downstream effector of ferroptosis. Across multiple ICH models, SARM1 deficiency preserved axonal integrity, and reduced neuronal death and long-term neurological dysfunction. In primary neurons, genetic deletion or pharmacological inhibition of SARM1 protected against hemin- or erastin-induced ferroptotic death, implicating SARM1-dependent NAD⁺ depletion and metabolic collapse in ferroptotic injury. SARM1 deletion also enhanced NRF2-associated antioxidant defenses and glutathione reserves, providing complementary protection. Together, these findings position ferroptosis as an upstream activator of SARM1-mediated degeneration. More broadly, they illustrate that accounting for the spatial complexity of susceptible cells may reveal previously unrecognized effectors of ferroptotic injury. By linking iron-dependent cell death to programmed axon degeneration, our work establishes SARM1 as a multimodal therapeutic target for ICH, a disease lacking effective neuroprotective treatments. Protecting both axonal and somal compartments may therefore offer superior neuroprotective potential compared to therapeutic strategies focused on neuronal soma alone.

## Main

Interest in ferroptosis, an iron-dependent form of regulated cell death, is rapidly expanding across acute and chronic neurological disorders, including stroke and Alzheimer’s disease.^1–3^ Despite this growing interest, few neurological disease models satisfy the stringent chemical, mechanical, and biological criteria established to define ferroptotic injury in vitro and in vivo.^4–7^ Intracerebral hemorrhage (ICH), a common and devastating form of stroke for which no effective cytoprotective treatments are available in humans, is a notable exception, fulfilling many, if not all, of these criteria.^8,9^ Indeed, ferroptosis inhibitors tested to date in experimental ICH models consistently reduce neuronal death and improve sensorimotor function, an integrated measure of neuronal integrity (Fig 1a).^8–15^ These observations establish ICH as a particularly compelling disease model in which to investigate the interplay between ferroptosis and other established mechanisms of neuronal injury.

**Fig. 1:**
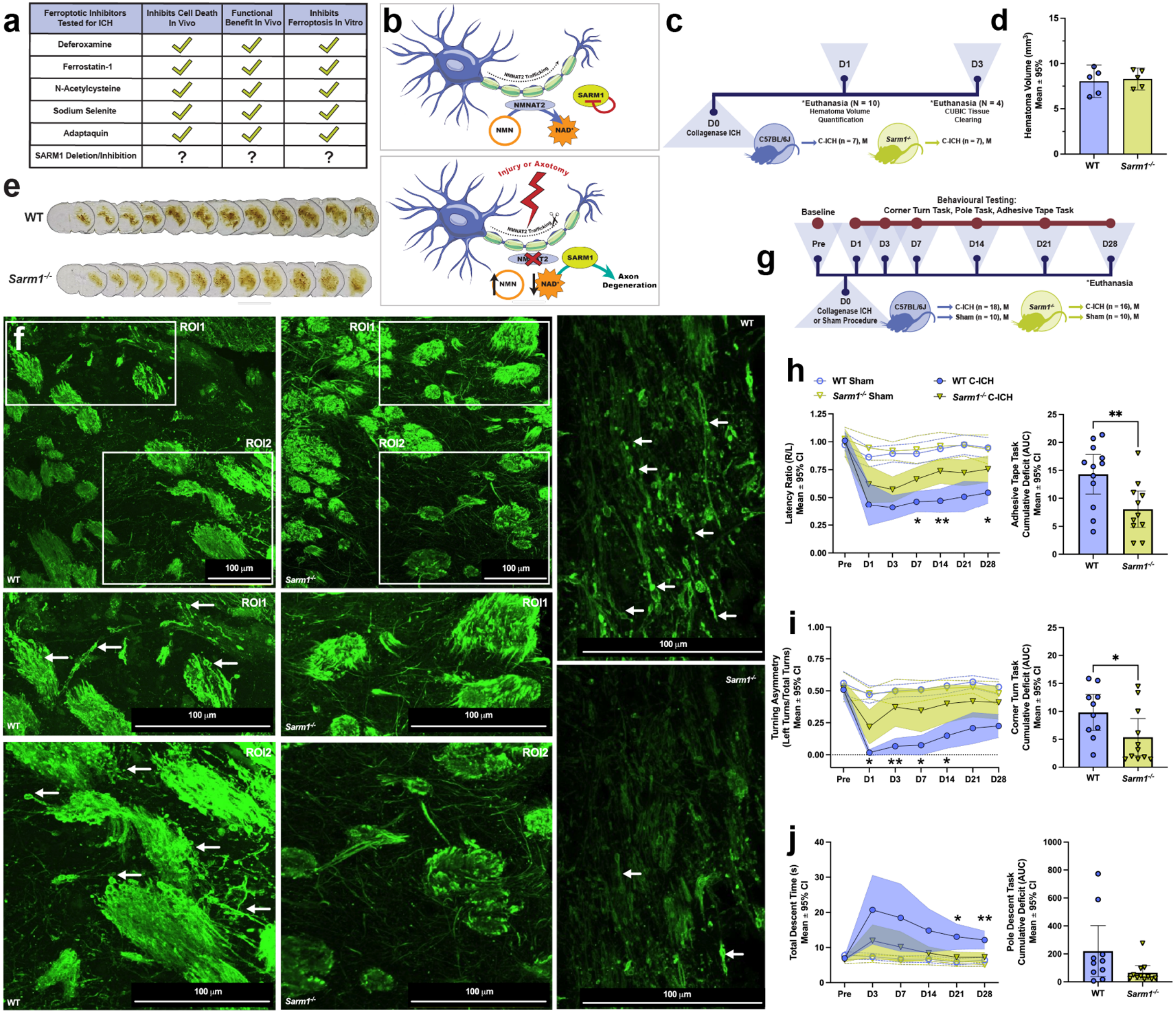
*Sarm1* deficiency confers functional and histological benefit following collagenase intracerebral hemorrhage (ICH). **a,** In vitro and in vivo models of ICH show a high degree of congruency, with tested ferroptotic inhibitors exhibiting efficacy across both experimental settings. Whether SARM1 functions downstream of or cooperates with ferroptotic signaling in these settings remains to be established. **b,** Schematic of axonal NAD+ metabolism under physiological and pathophysiological conditions. Under normal conditions (Top), axonal SARM1 remains in an autoinhibited state, maintained by a low NMN/NAD+ ratio. NMNAT2 is constitutively trafficked down the axon, permitting continuous conversion of NMN to NAD+. Upon axonal injury, axotomy, or pathological stress (Bottom), NMNAT2 trafficking is disrupted, elevating the NMN/NAD+ ratio and triggering a conformational activation of SARM1. Its intrinsic NADase domain rapidly depletes remaining axonal NAD+, driving catastrophic metabolic failure and programmed axon degeneration. **c,** Experimental timeline for hematoma volume quantification (24 hours post-stroke; n = 5/group) and qualitative assessment of axonal integrity via neurofilament immunostaining in CUBIC-cleared tissue (72 hours post-stroke; n = 2/group) in *Sarm1^-/-^* versus WT mice. **d, e,** Scatter dot plot (d) and representative coronal section images (e) of 24 hour hematoma volume in *Sarm1^-/-^* versus WT mice. **f,** Representative maximum intensity projections of CUBIC-cleared tissue from the perihematomal dorsolateral striatum, illustrating pan-axonal staining via neurofilament-medium chain (NF-M) immunolabelling following ICH in WT versus *Sarm1^-/-^* mice. Boxes in top left and middle panels denote regions of interest (ROIs) that are shown at a higher magnification in panels below. White arrows denote axonal beading, indicative of early degeneration. **g,** Experimental timeline for behavioural assessments conducted over 28 days following ICH or sham procedure in *Sarm1^-/-^* versus WT mice, including the adhesive tape task, corner turn task, and pole task. Listed group sizes are prior to experimental exclusions and mortality. **h, i, j**, Longitudinal performance over time (left) and area under the curve (AUC; right) on the adhesive tape (h), corner turn (i), and pole (j) tasks in *Sarm1^-/-^* versus WT mice (n = 10/group for shams, n = 12/group for WT ICH, n = 11/group for *Sarm1^-/-^* ICH). Significant differences between *Sarm1^-/-^* versus WT ICH groups are indicated by asterisks. All graphs are visualized as mean ± 95% confidence interval, with independent biological replicates shown. Comparisons between two groups were conducted using Welch’s *t*-test. Longitudinal comparisons between groups were conducted using repeated measures two-way ANOVA, followed by Tukey’s multiple comparisons test. \**p*<0.05, \*\**p*<0.01.

Neuroprotective strategies for ICH have historically focused on preserving neuronal cell bodies. Yet the remarkable spatial complexity of neurons, whose axons can extend several feet beyond the soma, renders these processes uniquely vulnerable to injury. Bleeding in cortical or subcortical structures directly damages white matter tracts that traverse the lesion, interrupting the commissural, association, and descending projection fibres that mediate coordinated neurological function.^16^ Accordingly, this axonal damage and subsequent degeneration contributes substantially to neurological disability following ICH,^17,18^ and can occur independently of, or precede, neuronal cell body death, as characteristic of programmed Wallerian or Wallerian-like axon degeneration.^19–21^

Intensive work over the past decade has revealed that programmed axon degeneration is mediated by sterile alpha and TIR motif-containing 1 (SARM1), an evolutionarily conserved NAD⁺-consuming enzyme.^22,23^ Under physiological conditions, SARM1 activation is restrained by nicotinamide mononucleotide adenylyltransferase 2 (NMNAT2), a labile axonal survival factor that sustains NAD⁺ synthesis and limits accumulation of nicotinamide mononucleotide (NMN).^24–26^ When axonal injury or stress disrupts anterograde NMNAT2 transport, its depletion^27^ elevates the NMN/NAD⁺ ratio, relieving auto-inhibition of SARM1’s Toll/interleukin-1 receptor (TIR) domains and assembling an active enzymatic site.^26,28^ The resulting NAD^+^ loss triggers downstream destructive signalling, calcium influx, and ultimately axonal collapse and fragmentation (Fig. 1b);^29^ importantly, this process can be accompanied by death of the soma, depending on the nature of the stressor.^30^ Although SARM1 contributes to axonal degeneration across diverse neurological disorders, whether ferroptotic stress engages this molecular machinery to amplify axonal degeneration, neuronal death, and sensorimotor impairment, remains unknown.

Here, through integrating complementary in vivo models of ICH and in vitro models of ferroptotic injury, we demonstrate that SARM1 mediates axonal degeneration, neuronal death, and neurological impairment following hemorrhagic stroke. In turn, we show that ferroptotic stress engages SARM1-dependent NAD^+^ depletion and neuronal injury, providing a mechanistic link between ferroptosis and the machinery of programmed axon degeneration. By revealing how the compartmentalized architecture of neurons engages distinct effectors of ferroptotic death, our findings establish SARM1 as a promising therapeutic target for preserving cellular integrity and neurological function following ICH and related, ferroptosis-inducing, central nervous system pathologies.

### SARM1 deficiency preserves axonal integrity and improves neurological outcomes following intracerebral hemorrhage

To determine whether SARM1 contributes to neurological injury following ICH, we first examined axonal pathology and functional recovery in wild-type (WT) and *Sarm1^-/-^* mice subjected to experimental hemorrhagic stroke. We initially employed the collagenase model, in which stereotaxic injection of bacterial collagenase disrupts the vascular basal lamina, producing progressive hemorrhage and hematoma expansion over approximately 6-12 hours.^31,32^ This model reproduces important features of spontaneous ICH,^31^ results in marked axonal pathology (Extended Data Fig. 1), and provides an established setting in which to examine the consequences of ferroptotic injury (Fig. 1a).^8–15^ We assessed hematoma volume at 24 hours, and axonal integrity at 72 hours following ICH induction (Fig. 1c). Hematoma volumes were comparable between WT and *Sarm1^-/-^* mice (Fig. 1d,e), indicating that SARM1 deficiency did not substantially alter the extent of hemorrhage (bleeding) at this time point. Despite comparable hematoma burden, *Sarm1^-/-^* mice exhibited markedly reduced perihematomal axonal pathology, including diminished axonal beading, fragmentation, and tract disorganization (Fig. 1f). These findings identify SARM1 as a contributor to early axonal degeneration following hemorrhagic injury, independently of detectable differences in hematoma volume.

We next investigated whether preservation of axonal integrity was accompanied by improved neurological recovery. WT and *Sarm1^-/-^* mice underwent collagenase-induced ICH or sham surgery, followed by longitudinal assessment of sensorimotor function (Fig. 1g). Although both genotypes developed neurological impairments following hemorrhage, *Sarm1^-/-^* mice exhibited attenuated deficits and improved recovery across several clinically relevant behavioral measures. Cumulative performance, assessed by area under the curve (AUC), differed significantly between genotypes on the adhesive removal and corner turn tasks (Fig. 1h,i). Performance on the pole test also favored *Sarm1^-/-^* mice at later time points, although the cumulative AUC difference did not reach statistical significance. Together, these findings indicate that SARM1 deficiency limits early axonal degeneration and is associated with improved long-term neurological recovery following ICH.

To determine whether these protective effects extended to a complementary hemorrhagic stroke model, we next examined WT and *Sarm1^-/-^* mice following intrastriatal injection of autologous blood (Fig. 2a). Unlike collagenase-induced hemorrhage, this model permits investigation of the neurotoxic consequences of extravasated blood components without requiring enzymatic disruption of the vascular basal lamina.^31^ Residual hematoma volumes at 72 hours were comparable between genotypes (Fig. 2b,c), suggesting that SARM1 deficiency did not influence hematoma growth or clearance over this interval.

**Fig. 2:**
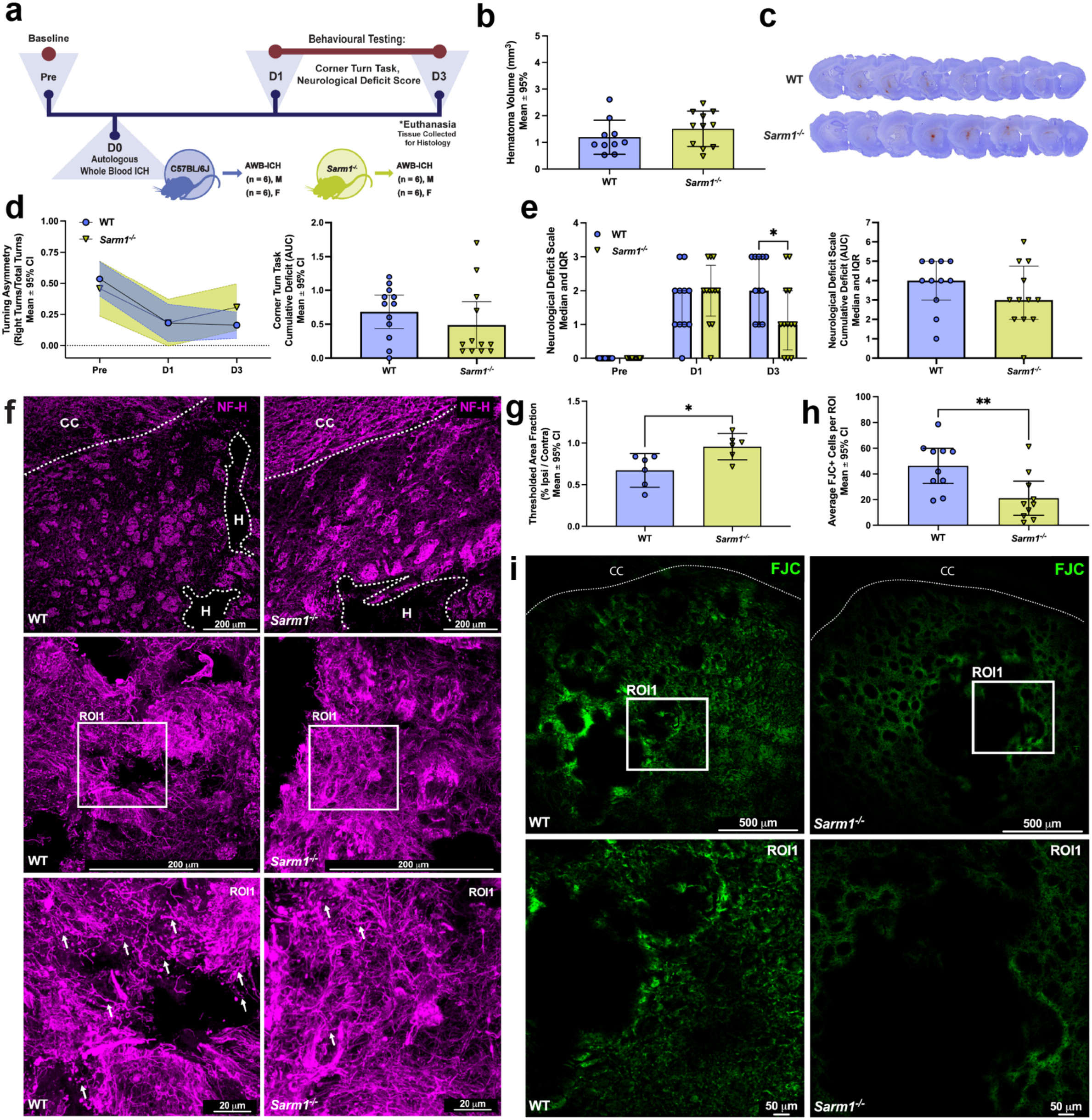
*Sarm1* deficiency mitigates functional deficits, axonal injury, and cell death following autologous blood-induced intracerebral hemorrhage (ICH). **a**, Experimental timeline for longitudinal assessment of behavioural outcomes over the first three days following ICH in *Sarm1^-/-^* versus WT mice, including the corner turn task and neurological deficit scale (NDS) scores. Tissue was collected at 72 hours post-ICH for histological analyses. Listed group sizes are prior to experimental exclusions and mortality. b, c, Scatter dot plot showing remaining hematoma volume at 72 hours in *Sarm1^-/-^* versus WT mice (b; n = 11/group for *Sarm1^-/-^*, n = 10/group for WT), with representative cresyl violet-stained coronal sections (c). d, e, Longitudinal performance (Left) and area under the curve (AUC; Right) on the corner turn task (d) and neurological deficit scale (e) in *Sarm1^-/-^* versus WT mice (n = 12/group for *Sarm1^-/-^*, n = 11/group for WT). **f,** Representative maximum intensity projections of striatal tissue stained with neurofilament-heavy chain (NF-H) in *Sarm1^-/-^* versus WT mice. White boxes in the middle panels indicate a region of interest (ROI) shown at a higher magnification in the panels below. White arrows indicate axonal beading and fragmentation, indicative of ongoing degeneration of mature axons. **g,** Scatter dot plot showing the ipsilateral to contralateral ratio of neurofilament % area fraction as a measure of axonal integrity in WT versus *Sarm1^-/-^* mice (n = 11/group for *Sarm1^-/-^*, n = 10/group for WT). **h,** Scatter dot plot showing the average number of dead or dying perihematomal neurons, as measured by the number of Fluoro-Jade C (FJC)-positive cells per region of interest (ROI), averaged across three perihematomal ROIs imaged at 40x magnification (n = 10/group for *Sarm1^-/-^*, n = 10/group for WT). **i,** Representative maximum intensity projections of perihematomal striatal tissue stained with FJC in WT versus *Sarm1^-/-^* mice. White boxes in the top panels indicate regions of interest (ROI) along the perihematomal border, shown at 20x magnification in the panels below). All plots are visualized as mean ± 95% confidence interval. Comparisons between two groups were conducted using Welch’s *t*-test or Mann-Whitney test, as appropriate. Longitudinal comparisons between groups were conducted using either multiple Mann-Whitney tests, or repeated measures two-way ANOVA, followed by Tukey’s multiple comparisons test, as appropriate. \**p*<0.05, \*\**p*<0.01.

Consistent with our findings in the collagenase model, *Sarm1^-/-^* mice showed improved neurological function following autologous blood injection. Although differences in the corner turn task did not reach statistical significance, neurological deficit scale scores were significantly reduced in *Sarm1^-/-^* mice at day 3 (Fig. 2d,e). Importantly, these functional differences were accompanied by preservation of perihematomal axonal integrity, with fewer morphological features of axonal degeneration in *Sarm1^-/-^* mice (Fig. 2f). Quantitative segmentation analysis of neurofilament-heavy chain (NF-H) immunoreactivity demonstrated greater preservation of mature ipsilateral axonal area fraction relative to the contralateral hemisphere in *Sarm1^-/-^* animals (Fig. 2g).

SARM1 deficiency also reduced perihematomal neuronal injury. Fluoro-Jade staining revealed more than twice as many degenerating neurons on average per perihematomal region of interest in WT mice compared with *Sarm1^-/-^* mice (Fig. 2h,i). Therefore, across two complementary models of ICH, loss of SARM1 attenuated axonal degeneration and neuronal injury, with accompanying improvements in neurological outcomes. These findings suggest that SARM1-dependent degeneration contributes to the early secondary neural injury caused by ICH, raising the possibility that ferroptotic stress engages this pathway.

### Loss of *Sarm1* or pharmacological inhibition protects primary neurons against ferroptotic stress

Having established the in vivo contribution of *Sarm1* to ICH pathology, we next sought to determine whether its neuroprotective role intersects with ferroptosis. Using an in vitro model of ferroptosis in primary cortical neurons (Fig. 3a), we directly probed the relationship between *Sarm1* and ferroptotic stress, using both hemin (a class IV ferroptosis inducer modelling heme-mediated toxicity following ICH), and erastin (a class I ferroptosis inducer targeting system Xc^-^ to induce systemic glutathione depletion).^33^ We first conducted a dose-response experiment, exposing primary cortical neurons isolated from WT versus *Sarm1^-/-^* to hemin and erastin over a 24-hour period (Fig. 3c, d). We found that *Sarm1^-/-^* cultures exhibited an attenuated loss of viability relative to WT following both exposure to hemin and erastin (Fig. 3c, d); ferroptotic death in both WT and *Sarm1^-/-^* cultures was rescuable via co-treatment with N-acetylcysteine (NAC), an antioxidant and established ferroptotic inhibitor (Fig. 3c, d).^9,15^

**Fig. 3:**
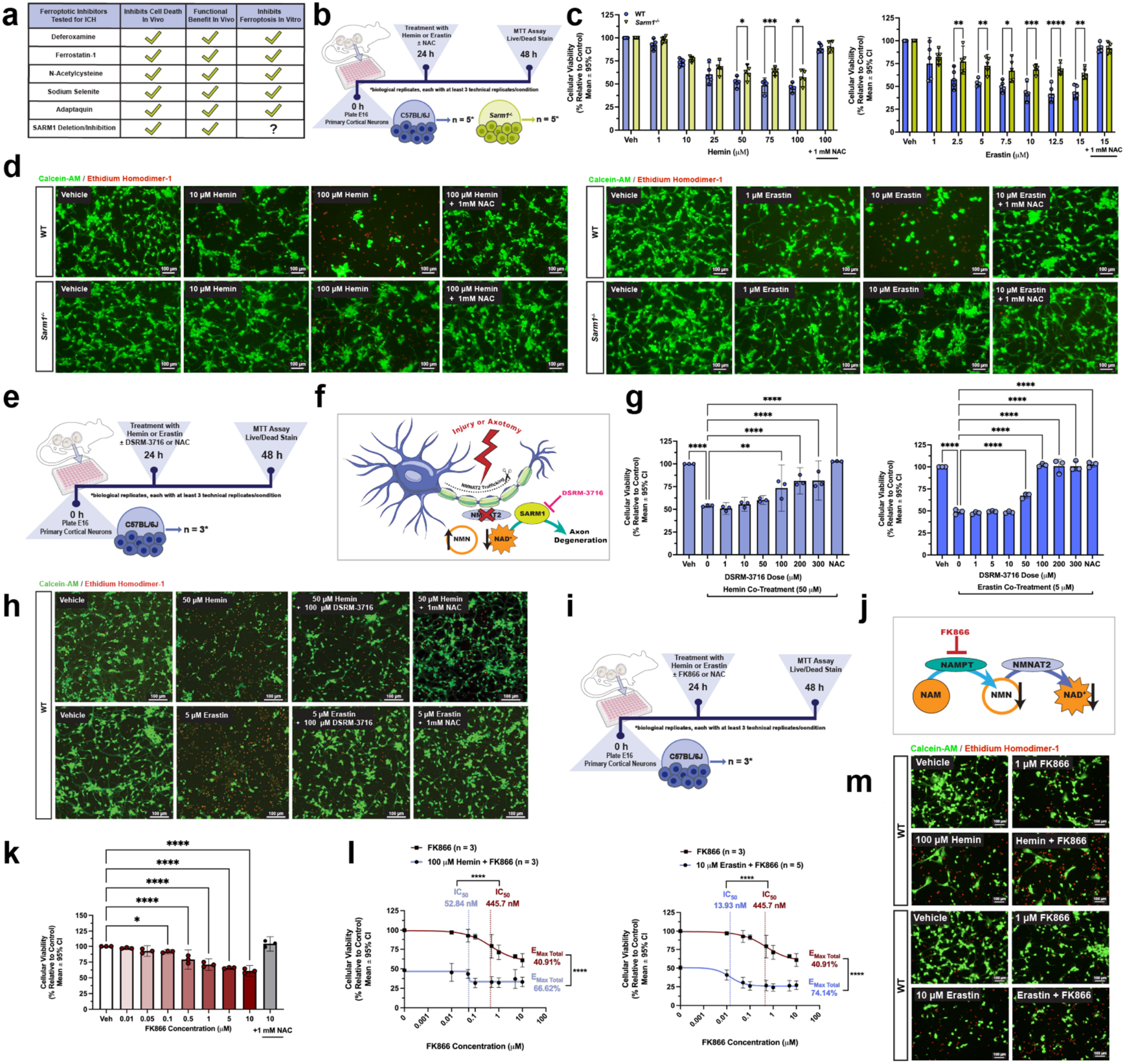
Genetic and pharmacological *Sarm1* inhibition is protective against both hemin- and erastin-induced ferroptosis in primary cortical neurons. **a**, To assess mechanistic links between SARM1 activation and ferroptosis, SARM1’s role was evaluated in established in vitro models of neuronal ferroptosis. b, Experimental timeline. Primary cortical neurons were isolated from wild-type (WT; n = 5) and *Sarm1^-/-^* (n = 5) mice at embryonic day 16 (E16), incubated for 24 hours, and treated with either hemin or erastin (± N-acetylcysteine; NAC), with cell viability (MTT) and live-dead staining (calcein/ethidium homodimer-1) assessed at 24 hours post-treatment. c, Cell viability normalized to vehicle controls upon either hemin (left) or erastin (right) exposure (± NAC). d, Representative live-dead images of WT versus *Sarm1^-/-^*cultures exposed to hemin (left) or erastin (right), ± NAC. e, Experimental timeline for WT neurons (n = 3 biological replicates) treated with hemin or erastin, ± rescue with SARM1 inhibitor DSRM-3716, with the same 24 hour assay endpoints. f, Schematic illustrating the inhibition of SARM1’s intrinsic NADase domain by DSRM-3716. g, Rescue of hemin (left) or erastin (right) induced toxicity in WT neurons across increasing DSRM-3716 doses. h, Representative live-dead images of WT cultures treated with hemin or erastin, ± rescue with NAC or DSRM-3716. i, Experimental timeline for WT neurons (n = 3 biological replicates) treated with FK866 (± hemin, erastin, or NAC), with the same 24 hour endpoints. j, Schematic for inhibition of NAMPT-mediated NAD+ scavenging by FK866. k, Cell viability upon 24 hours of FK866 treatment (± NAC). l, Dose-response curves showing decreased IC_50_ and maximum efficacy (E_max_) upon 24 hours of co-treatment with FK866 with hemin (left) or erastin (right). m, Representative live-dead images of WT cultures following 24 hours of FK866 treatment (± hemin, erastin, or NAC). All scatter dot plots are visualized as mean ± 95% confidence interval; individual points represent independent biological replicates, each of which were conducted in triplicate technical replicates. Statistical comparisons between genotypes were conducted using two-way ANOVA followed by Sidak’s multiple comparisons test. Statistical comparisons within wild-type cultures alone were conducted using one-way ANOVA followed by Dunnett’s multiple comparison’s test. Dose-response curves were analyzed using non-linear regression with a variable slope model, comparing best-of-fit parameters across datasets via extra sum-of-squares F test. Asterisks indicate post-hoc significance between genotypes or treatments in all cases; \**p*<0.05, \*\**p*<0.01, \*\*\**p*<0.001, \*\*\*\**p*<0.0001.

To test whether the neuroprotection conferred by *Sarm1* knockout stems specifically from the elimination of SARM1’s intrinsic NADase activity, we then treated WT primary cortical neurons with the selective SARM1 inhibitor DSRM-3716^34^ during challenge with LD_50_ doses of erastin or hemin (Fig. 3e, f; LD_50_ = dose that reduces cell viability by 50%). Pharmacological inhibition of SARM1 robustly protected against ferroptotic cell death induced by both agents, phenocopying the genetic knockout (Fig. 3g, h).

Under basal conditions, neurons and other cell types rely heavily on the salvage pathway driven by nicotinamide phosphoribosyltransferase (NAMPT) to maintain NAD^+^ and downstream NADP(H) pools.^35,36^ To directly test whether disrupting this pathway independently sensitizes neurons to oxidative stress, we treated WT primary cortical neurons with FK866, a classic small-molecule inhibitor of NAMPT (Fig. 3i, j).^35^ We observed a dose-dependent loss of neuronal viability following 24 hours of FK866 treatment, which was rescuable via NAC, demonstrating that NAD^+^ depletion directly undermines cellular antioxidant defences and feeds into oxidative cell death (Fig. 3k). When neurons were co-treated with an LD_50_ dose of hemin or erastin alongside FK866, this significantly sensitized cultures to NAMPT inhibition, shifting the dose-response curves to the left (lowering the IC_50_, or half-maximal inhibitory concentration; Fig. 3l, m). Live-dead staining confirmed that this was not simply a metabolic effect. Together, these findings indicate that baseline NAD^+^ availability dictates neuronal ferroptotic tolerance.

### SARM1 mediates NAD⁺ depletion downstream of ferroptotic stress

We next investigated the temporal relationship between ferroptotic stress and SARM1-dependent metabolic dysfunction. Because NAD^+^ depletion can occur as a consequence of advanced cellular injury, we first identified an experimental window preceding overt neuronal death following exposure to LD_50_ concentrations of hemin or erastin. Viability measurements established that both WT and *Sarm1^-/-^* neurons remained largely viable during the first 8 hours of treatment, permitting analysis of early metabolic changes (Fig. 4a–c; Extended Data Fig. 2a– f) that are not a consequence of death.

**Fig. 4:**
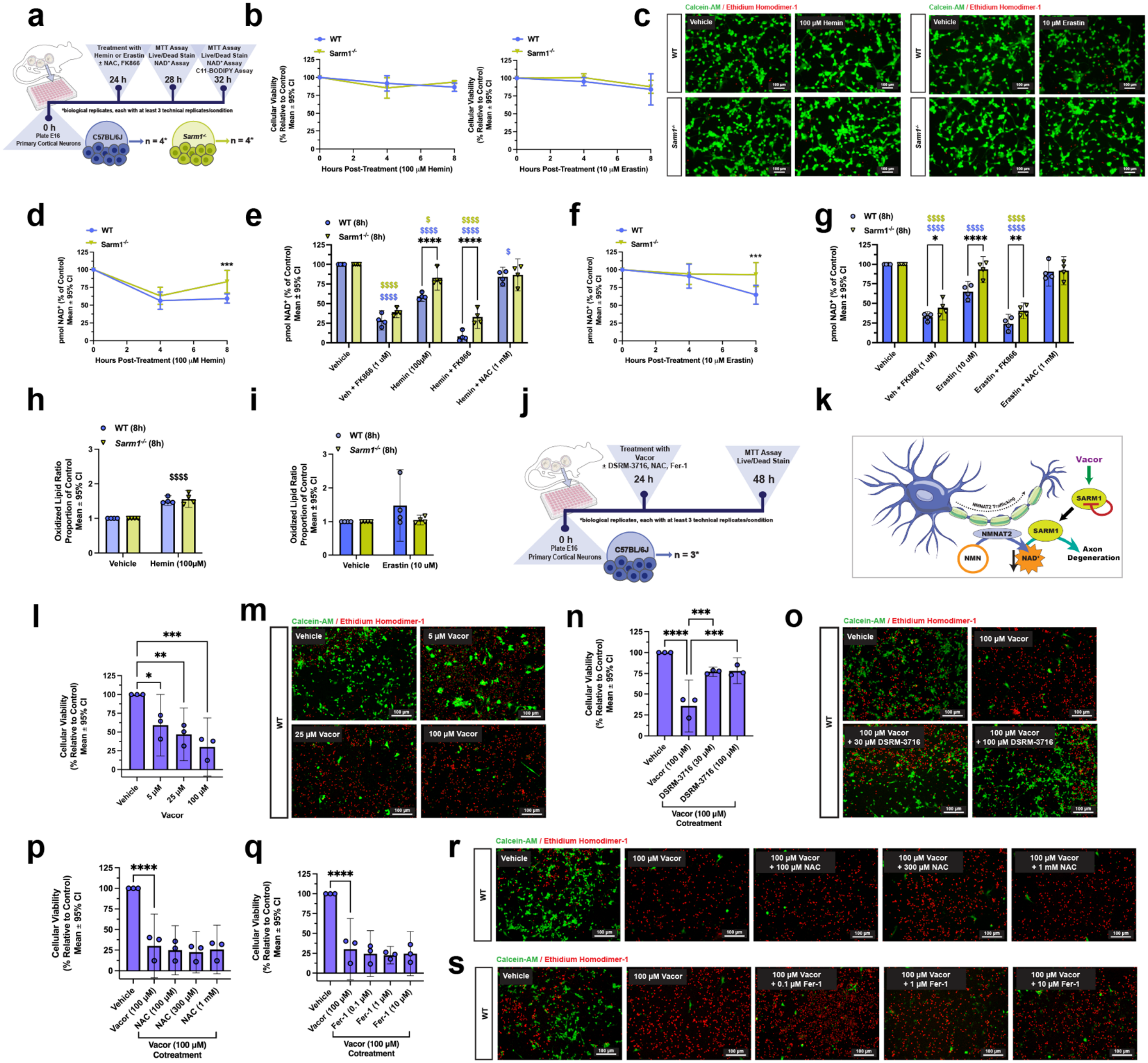
*Sarm1* mediates NAD^+^ depletion prior to ferroptotic death in primary cortical neurons but is insufficient to independently induce ferroptotic death. **a**, Experimental timeline. Wild-type (WT; n = 4) and *Sarm1^-/-^* (n = 4) primary cortical neurons were isolated at embryonic day 16 (E16), incubated for 24 hours, and treated with hemin or erastin (± FK866 or N-Acetylcysteine; NAC), or FK866 alone. Cell viability (MTT), live-dead staining, and NAD^+^ levels were assayed at 4 and 8 hours post-treatment, with lipid peroxidation measured at 8 hours via C11-BODIPY assay. b, Cell viability over time in WT versus *Sarm1^-/-^* cultures treated with hemin (left) or erastin (right). c, Representative live-dead images of WT and *Sarm1^-/-^* cultures after 8 h of hemin (left) or erastin (right) treatment. d, f, NAD^+^ levels over time normalized to vehicle control following hemin (d) or erastin (f) treatment in WT versus *Sarm1^-/-^* cultures. e, g, NAD^+^ levels normalized to vehicle control following 8 h of hemin (e) or erastin (g) treatment. h, i, Lipid peroxidation (C11-BODIPY) relative to controls following 8 h of exposure to hemin (h) or erastin (i). j, Experimental timeline. Primary cortical neurons were isolated at E16 from WT (n = 3) mice, incubated for 24 hours, and treated with vacor to directly induce SARM1 activation, with or without NAC, ferrostatin-1, or DSRM-3716 co-treatment. Assays for cell viability (MTT) and live-dead staining were performed at 4 and 8 hours post-treatment. k, Schematic illustrating the direct activation of SARM1’s intrinsic NADase domain by vacor. l, m, Cell viability dose-response (l) and representative live-dead images (m) following 24 h of vacor treatment. n, o, Cell viability (n) and corresponding representative live-dead images (o) following 24 h of vacor treatment with or without DSRM-3716 co-treatment. p–s, Cell viability (p, q) and corresponding representative live-dead images (r, s) following 24 h of vacor treatment with or without NAC (p, r) or ferrostatin-1 (q, s) co-treatment. All plots are visualized as mean ± 95% confidence interval; scatter dot plots depict individual biological replicates, each conducted in triplicate, while line plots depict mean of individual biological replicates for each genotype. Statistical significance was determined by two-way ANOVA with Sidak’s test (genotype comparisons) or one-way ANOVA with Dunnett’s test (WT within-group comparisons). Significance is denoted as follows: # denotes a significant main effect of genotype (#p<0.05); $ denotes treatment vs. vehicle across genotypes (black), in WT (blue) alone, or in *Sarm1^-/-^* (green) alone ($*p*<0.05, $$$$*p*<0.0001); and * denotes within-treatment genotype differences or treatment effects (\**p*< 0.05, \*\**p* < 0.01, \*\*\**p* < 0.001, \*\*\*\**p*< 0.0001).

Hemin exposure induced a rapid reduction in neuronal NAD⁺ levels within 4 hours in both WT and *Sarm1^-/-^* cultures (Fig. 4d; Extended Data Fig. 2g). This initial response was therefore largely independent of SARM1, indicating that hemin can disrupt NAD⁺ homeostasis through additional mechanisms. However, the subsequent trajectories differed markedly between genotypes. Whereas NAD⁺ levels remained depressed in WT neurons, *Sarm1^-/-^* neurons exhibited recovery, resulting in a significant genotype-dependent difference by 8 hours. Cotreatment with NAC attenuated NAD⁺ depletion (Fig. 4e), linking this metabolic response to the activation of 5-lipoxygenase and accumulation of electrophilic lipids that occurs upon hemin exposure, as previously established in our laboratory.^15^

Erastin produced a distinct temporal profile. Unlike hemin, erastin did not significantly reduce NAD⁺ levels in either genotype at 4 hours, consistent with its established dependence in neurons on 12/15 lipoxygenase (not 5-lipoxygenase),^37^ and a more gradual development of metabolic stress following system Xc^-^ inhibition (Fig. 4f; Extended Data Fig. 2h).^33^ By 8 hours, however, WT neurons exhibited significantly greater NAD⁺ depletion than *Sarm1^-/-^* neurons, and this reduction was attenuated by NAC (Fig. 4g). Thus, despite differences in the kinetics and pathways of the initiating insults, both hemin and erastin produced a later SARM1-dependent component of NAD⁺ loss.

To examine whether this genotype-dependent difference persisted when NAD⁺ salvage was compromised, we combined ferroptotic stimuli with NAMPT inhibition using FK866. Differences in NAD⁺ availability between WT and *Sarm1^-/-^* neurons remained evident under these conditions (Fig. 4e,g), suggesting that the protection associated with SARM1 deficiency cannot be explained solely by differences in ongoing NAMPT-dependent NAD⁺ synthesis.

We also assessed lipid peroxidation during the early injury period. By 8 h, hemin significantly increased lipid peroxidation-associated signals, whereas erastin induced a smaller, non-significant increase relative to vehicle. Under both conditions, however, the extent of lipid peroxidation was comparable between WT and *Sarm1^-/-^* neurons (Fig. 4h, i).

These observations suggest that the SARM1-dependent differences in NAD⁺ availability and survival are not accompanied by corresponding differences in this measure of lipid oxidation, raising the important possibility that lipid peroxidation lies upstream of SARM1 activation.

Together, these findings indicate that ferroptotic stress produces a temporally distinct SARM1-dependent component of metabolic dysfunction, consistent with recruitment of the SARM1 degeneration pathway downstream of the initiating insult.

To further examine the relationship between SARM1-dependent neurodegeneration and ferroptosis, we asked whether direct SARM1 activation was sufficient to induce a ferroptosis-sensitive form of neuronal death. We exposed WT neurons to Vacor, a neurotoxic nicotinamide analogue that activates SARM1 through its regulatory allosteric site (Fig. 4j,k).^38^ Vacor induced concentration-dependent neuronal death (Fig. 4l,m), which was prevented by DSRM-3716 (Fig. 4n,o), confirming the SARM1 dependence of this response. In contrast, neither NAC nor ferrostatin-1 protected against Vacor-induced death under the conditions examined (Fig. 4p–s). Thus, direct SARM1 activation triggered a neuronal death program that was not rescued by these ferroptosis-directed interventions. Together with the temporal NAD⁺ measurements, these results support an asymmetric relationship between the pathways: ferroptotic insults can engage SARM1-dependent metabolic degeneration, whereas direct SARM1 activation does not necessarily reproduce ferroptotic cell death.

### SARM1 deficiency is associated with an NRF2-linked antioxidant transcriptional program

Although acute pharmacological inhibition of SARM1 protected neurons against ferroptotic injury, constitutive *Sarm1* deletion may additionally influence basal cellular stress responses. Previous studies from our laboratory have identified several transcriptional pathways that regulate neuronal susceptibility to ferroptosis. These include pro-death signaling mediated by activating transcription factor 4 (ATF4) in cortical and midbrain dopaminergic neurons,^14,39^ as well as neuroprotective transcriptional responses induced by selenium and a novel selenopeptide through activation of TFAP2C and SP1, which confer protection against ferroptotic, excitotoxic and apoptotic injury.^13^ Additionally, our work and that of others have implicated nuclear factor erythroid 2-related factor 2 (NRF2), particularly in astrocytes, in non-cell-autonomous protection against neuronal oxidative injury and ferroptosis.^40^ Together, these findings highlight the importance of transcriptional regulation in determining neuronal vulnerability to ferroptotic stress. We therefore investigated whether constitutive SARM1 deficiency was associated with transcriptional adaptations that could enhance neuronal resistance to ferroptosis.

To identify candidate pathways, we analyzed an existing bulk RNA-sequencing dataset (GSE280862) generated from purified cortical neurons isolated from WT and *Sarm1^-/-^* mice seven days after subcortical ischemic stroke.^41^ Although distinct from hemorrhagic stroke, this model provided an opportunity to identify injury-associated transcriptional programs influenced by SARM1 deficiency in neurons exposed to other forms of ferroptotic central nervous system (CNS) injury.^42^

We first examined differentially expressed genes using FerrDb, a curated database that classifies ferroptosis-associated genes as drivers, suppressors or markers (Fig. 5a).^43^ *Sarm1^-/-^* neurons exhibited altered expression of several ferroptosis-associated transcripts involved in cellular stress responses, lipid metabolism and iron regulation. Notably, the ferroptosis suppressor-associated genes *Slc7a11* and *Fads2* were upregulated, alongside genes implicated in metabolic adaptation, including *Slc2a1* and *Hsd17b11*.

**Fig. 5:**
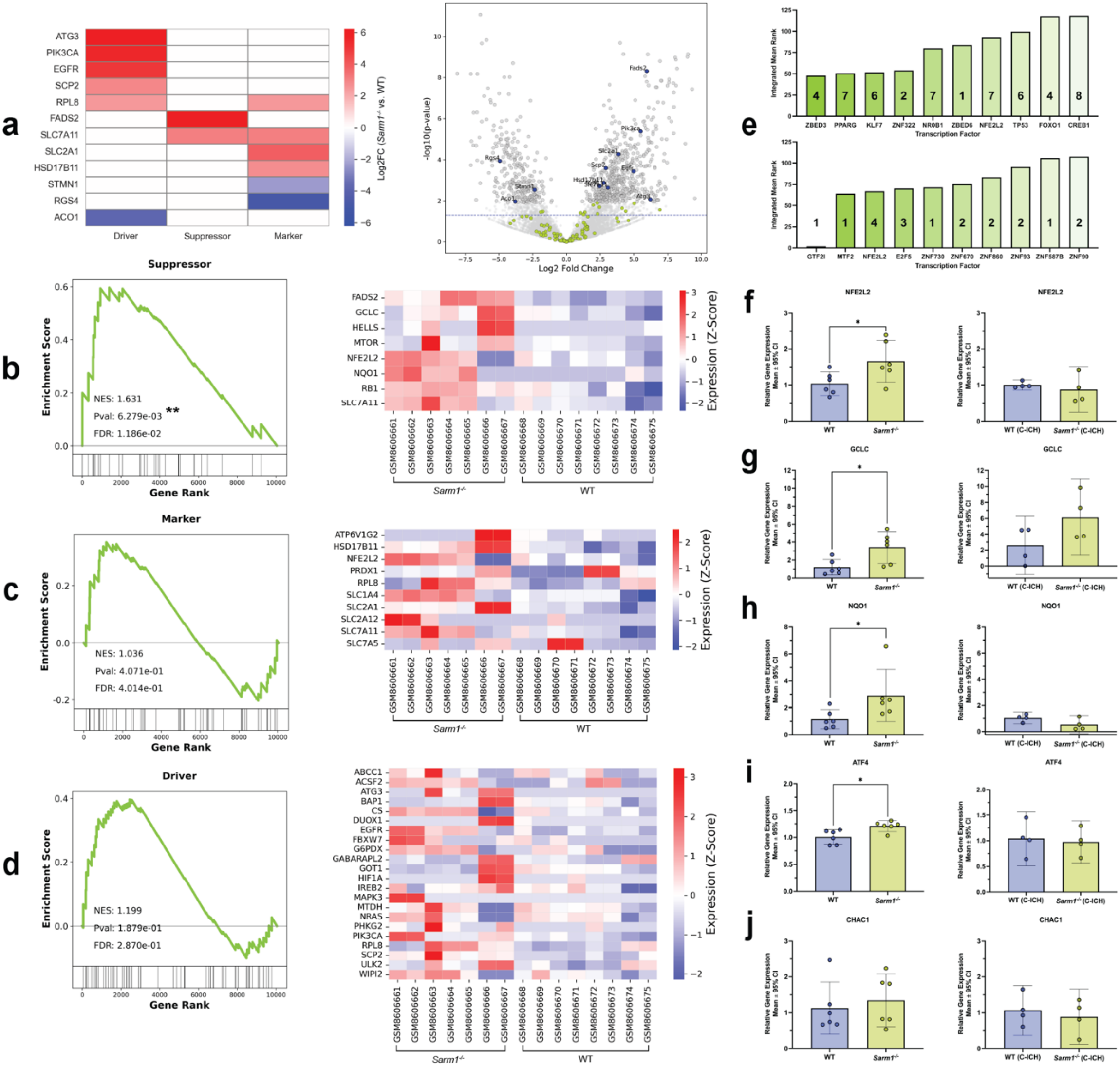
*Sarm1* deficiency promotes neuronal resilience through a constitutive and injury-responsive NRF2 antioxidant program. **a,** Heatmap (left) of differentially expressed genes (DEGs; pyDESeq2 Wald test, two-sided, followed by Benjamini-Hochberg FDR, *p*_adj_<0.05) belonging to FerrDb “Driver,” “Suppressor,” and “Marker” categories in cortical neurons isolated from *Sarm1^⁻/⁻^* (n = 7) versus WT (n = 8) mice following subcortical ischemic stroke (GSE280862). In the volcano plot (right), the blue line denotes the nominal significance threshold (*p*<0.05); blue dots indicate FerrDb-related genes meeting the adjusted p-value threshold (*p*_adj_<0.05) while green dots represent non-significant FerrDb genes (*p*_adj_ ≥0.05). Dark and light grey dots represent non-FerrDb-related genes meeting or failing to meet the adjusted significance threshold, respectively. **b–d,** Mountain plots are shown (left) from pre-ranked gene set enrichment analysis (GSEA; using GSEApy, ranked descending by Wald statistic), along with heatmaps (right) of leading-edge genes within ferroptotic suppressor **(b)**, marker **(c)**, and driver **(d)** categories; heatmaps are expressed as z-scores. Significant enrichment was observed for the suppressor gene set, but not the marker or driver gene sets; significance indicated by asterisks, where \*\**p* < 0.01. **e,** ChEA3 transcription factor enrichment analysis (using mean rank integration) identified the top ten regulatory transcription factors associated with FerrDb DEGs (top) and leading-edge ferroptosis suppressors (bottom). Numbers listed on each bar denote the number of genes in each case that overlap with the corresponding transcription factor. **f–j,** RT-qPCR validation of NRF2 and select targets (*Nfe2l2, Gclc, Nqo1*) and ferroptotic stress-response genes (*Atf4, Chac1*) in cortical tissue from naïve (n = 6/group) or 24 h post-collagenase ICH (n = 4/group) *Sarm1^⁻/⁻^* and WT mice. Expression was calculated relative to WT via the 2^−ΔΔCt^ method, normalized to β-actin. Scatter dot plots show mean ± 95% confidence interval; significance determined by Welch’s *t*-test, \**p* < 0.05.

To determine whether these transcriptional changes reflected coordinated biological programs, we performed pre-ranked gene-set enrichment analysis (GSEA) using the FerrDb driver, suppressor and marker categories (Fig. 5b–d). Of these categories, only ferroptosis suppressors were significantly enriched in *Sarm1^-/-^* neurons. Leading-edge genes included *Nfe2l2*, encoding the antioxidant response regulator NRF2, together with established NRF2-responsive genes such as *Gclc*, *Nqo1* and *Slc7a11*. Complementary transcription factor enrichment analysis using ChEA3^44^ identified NRF2 among the highest-ranked candidate regulators of both the broader differentially expressed gene set and the leading-edge ferroptosis suppressors (Fig. 5e). These convergent analyses suggested that SARM1 deficiency was associated with a coordinated NRF2-linked antioxidant transcriptional signature.

Given our previous identification of ATF4-dependent pro-death signaling and selenium-dependent neuroprotective pathways in neuronal ferroptosis,^13,14^ we next investigated whether these transcriptional programs were similarly enriched. Using curated gene sets from MSigDB, we compared ATF4-associated signaling, selenium metabolism and selenoprotein pathways, and NRF2-dependent transcriptional responses. Of these pathways, only the NRF2-associated gene set showed significant enrichment in *Sarm1^-/-^* neurons (Extended Data Fig. 3a–c). These findings suggest that the transcriptional changes associated with SARM1 deficiency preferentially involve an NRF2-linked antioxidant program rather than a generalized activation of the other stress-response pathways examined.

To evaluate whether this transcriptional signature was also evident in the setting of hemorrhagic stroke, we measured selected transcripts by RT-qPCR in cortical tissue from naïve WT and *Sarm1^-/-^* mice and from animals collected 24 hours after collagenase-induced ICH (Fig. 5f– j). Consistent with the RNA-sequencing findings, naïve *Sarm1^-/-^* tissue exhibited increased expression of *Nfe2l2*, *Gclc* and*Nqo1* relative to WT controls. Although *Atf4* expression was modestly elevated, its downstream stress-response target *Chac1* was not significantly altered, providing no clear evidence of coordinated activation of this component of the ATF4-associated response.^13,14^

At 24 hours following collagenase ICH, expression of the examined transcripts did not differ significantly between genotypes, although *Gclc* expression remained higher on average in *Sarm1^-/-^* tissue. The absence of significant genotype differences at this time point may reflect the dynamic transcriptional response to acute hemorrhagic injury, although additional temporal analyses and cell types would be required to establish whether the NRF2-associated signature re-emerges during subsequent recovery.

Together, these analyses identify an NRF2-associated antioxidant transcriptional signature in SARM1-deficient neurons. In light of previous evidence implicating astrocytic NRF2 signaling in non-cell-autonomous neuronal protection,^40^ these findings raise the possibility that constitutive SARM1 deficiency is also associated with enhanced neuronal antioxidant defenses. This baseline transcriptional adaptation may provide a complementary mechanism of resistance to ferroptotic stress. Alongside axonal preservation, this could limit secondary perihematomal neurodegeneration and account for, at least in part, the improved behavioral preservation observed following hemorrhagic stroke.

### SARM1 deficiency expands neuronal glutathione reserves and enhances redox resilience

The enrichment of NRF2-associated genes, including components of the system Xc^-^/glutathione antioxidant pathway, suggested that SARM1 deficiency might alter neuronal glutathione homeostasis. Because glutathione availability is an important determinant of ferroptotic susceptibility,^1^ we next examined glutathione abundance and redox balance in WT and *Sarm1*^-/-^ primary cortical neurons during the early response to hemin or erastin.

We first confirmed that the initial 8-hour treatment interval preceded substantial neuronal death in both genotypes (Fig. 6b,c; Extended Data Fig. 4a–c). At equivalent plating densities, *Sarm1^-/-^* cultures contained approximately twice as much total glutathione as WT cultures under basal conditions, and this difference persisted across the time points examined following hemin or erastin exposure (Fig. 6d,e). When glutathione abundance was normalized to the corresponding vehicle-treated controls, hemin did not produce a significant relative reduction in total glutathione in either genotype. In contrast, erastin reduced total glutathione in both WT and *Sarm1^-/-^* neurons, consistent with inhibition of cystine import through system Xc^-^ (Extended Data Fig. 5a–d).

**Fig. 6:**
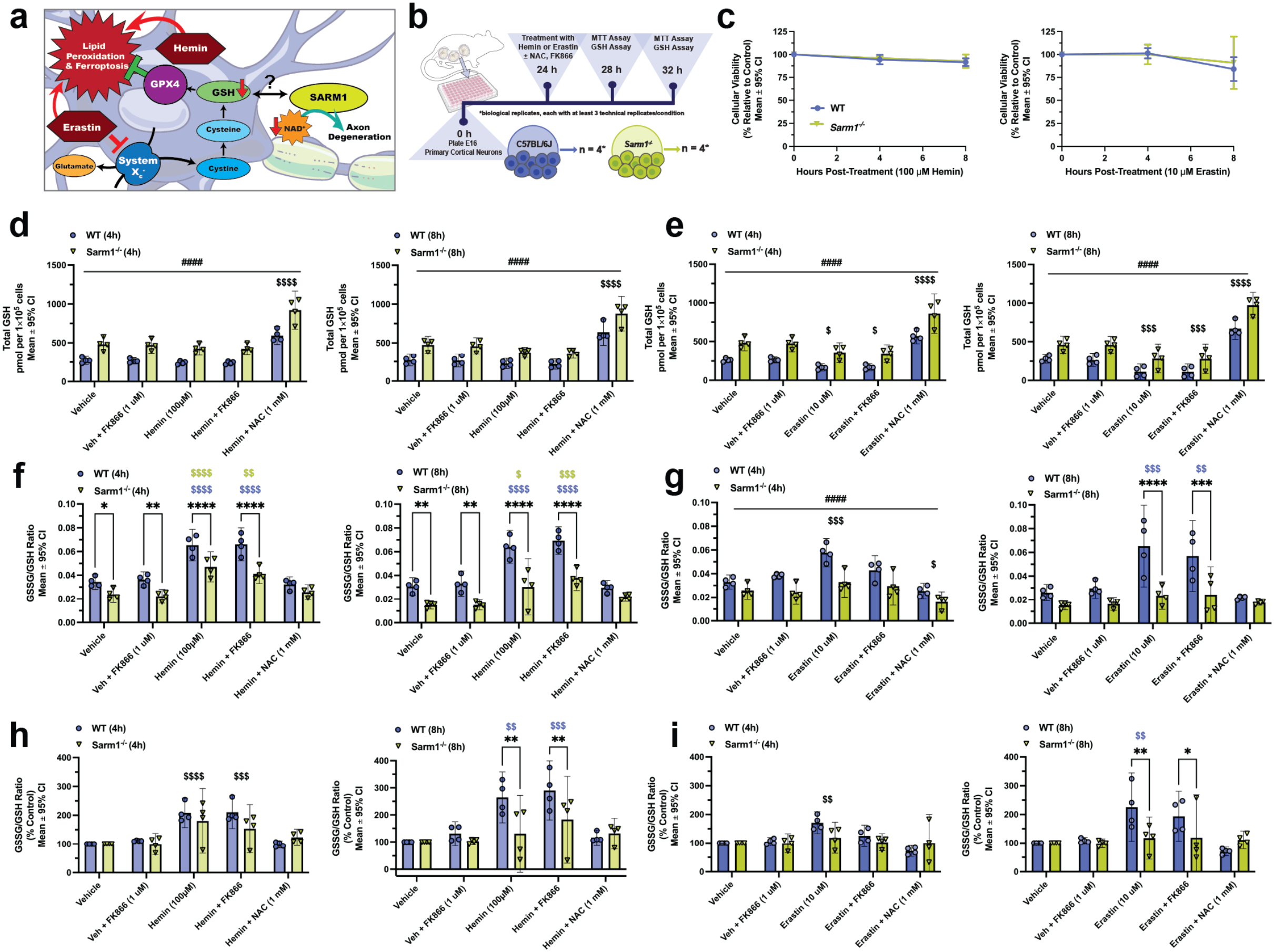
Loss of *Sarm1* confers a higher basal and stress-responsive antioxidant capacity, preserving glutathione homeostasis to protect against neuronal ferroptosis. **a**, Schematic illustrating the Xc^-^ /glutathione (GSH)/glutathione peroxidase 4 (GPX4) axis, the primary intracellular antioxidant defense against ferroptotic cell death. Although GSH depletion is a hallmark early response to ferroptotic stimuli, its intersection with *Sarm1* signaling remains undefined. b, Experimental timeline. Primary cortical neurons were isolated from either *Sarm1^-/-^* (n = 4) or wild-type (WT; n = 4) mice at embryonic day 16 (E16), incubated for 24 hours, and treated with erastin or hemin (± FK866 or N-Acetylcysteine; NAC), or FK866 alone, with endpoints including cell viability (colorimetric MTT assay) and measurement of glutathione (GSH; bioluminescent assay) after 4 and 8 hours of treatment. c, Cell viability over the first 8 hours following hemin (left) or erastin (right) treatment. d-i, Biochemical quantification in WT (n = 4) versus *Sarm1^-/-^* (n = 4) cultures treated with hemin or erastin (± FK866 or NAC; or FK866 alone) at 4 hours (left) and 8 hours (right): **d,** total GSH levels following hemin treatment; **e,** total GSH levels following erastin treatment; **f,** raw glutathione disulfide (GSSG)/GSH ratios reflecting absolute values following hemin treatment; **g,** raw GSSG/GSH ratios reflecting absolute values following erastin treatment; **h,** GSSG/GSH ratios normalized to vehicle control (media) following hemin treatment; **i,** GSSG/GSH ratios normalized to vehicle control (DMSO) following erastin treatment. All plots are visualized as mean ± 95% confidence interval; scatter dot plots depict individual biological replicates, each conducted in triplicate, while line plots depict mean of individual biological replicates for each genotype. Statistical significance was determined by two-way ANOVA with Sidak’s test. Significance is denoted as follows: # denotes a significant main effect of genotype (####p<0.0001); $ denotes treatment vs. vehicle across genotypes (black), in WT (blue) alone, or in *Sarm1^-/-^*(green) ($*p*<0.05, $$*p<*0.01, $$$p<0.001, $$$$*p*<0.0001); and * denotes within-treatment genotype differences (\**p*< 0.05, \*\**p* < 0.01, \*\*\*\**p*< 0.0001).

We next assessed the ratio of oxidized glutathione disulfide (GSSG) to reduced glutathione (GSH), an indicator of cellular glutathione redox balance. Under basal conditions, *Sarm1^-/-^* neurons exhibited a significantly lower GSSG/GSH ratio than WT neurons, consistent with a more reduced glutathione pool (Fig. 6f,g). As expected, both hemin and erastin increased the GSSG/GSH ratio after 4 hours of exposure, indicating an early shift toward glutathione oxidation in both genotypes. However, the subsequent redox responses diverged. By 8 hours, *Sarm1^-/-^* neurons showed substantial recovery toward baseline GSSG/GSH ratios, whereas WT neurons exhibited a sustained or progressive increase (Fig. 6h,i), indicative of growing oxidative stress. NAC cotreatment attenuated these changes across both genotypes, supporting the involvement of antioxidant-sensitive processes in the observed redox imbalance.

To investigate whether acute impairment of NAD⁺ salvage was sufficient to reproduce these changes in glutathione redox balance, we treated neurons with FK866, alone or in combination with hemin or erastin. FK866 did not significantly alter basal GSSG/GSH ratios or further exacerbate the glutathione oxidation associated with either ferroptotic stimulus under the conditions examined (Fig. 6h,i). Thus, acute NAMPT inhibition did not phenocopy the glutathione redox changes observed during ferroptotic stress, consistent with the notion that compromised redox metabolism lies upstream of SARM1 activation and NAD^+^ depletion.

These findings demonstrate that constitutive SARM1 deficiency is associated with expanded neuronal glutathione reserves and enhanced recovery of glutathione redox balance following ferroptotic insults. Together with the NRF2-associated transcriptional signature, they identify a complementary antioxidant phenotype that may contribute to the resistance of SARM1-deficient neurons to ferroptotic injury.

## Discussion

Ferroptosis is generally understood as a cell death process driven by iron-dependent lipid peroxidation, with multiple subcellular organelles dynamically contributing to its initiation and execution.^1,33^ Our findings extend this framework by demonstrating that ferroptotic stimuli engage SARM1, the central executioner of programmed axon degeneration, to amplify neuronal death. This unexpected convergence suggests that ferroptotic injury in neurons is not solely governed by the accumulation of lipid peroxides, but can be compounded by activation of an intrinsic and compartment-specific neurodegenerative program.

The placement of SARM1 downstream of ferroptotic stress is supported by a striking asymmetry in the response to pharmacological inhibition. Whereas canonical ferroptosis inhibitors N-acetylcysteine and ferrostatin-1 protect neurons from hemin- and erastin-induced death, neither prevents neuronal death following direct SARM1 activation with Vacor. Moreover, sustained hemin- and erastin-induced NAD+ depletion requires SARM1 and is prevented by N-acetylcysteine, establishing a mechanistic link between ferroptotic stress and SARM1-dependent metabolic collapse. Accordingly, SARM1 is not simply another component of the ferroptotic machinery; instead, it appears to function as a downstream amplifier of neuronal injury. This relationship is particularly interesting given recent evidence linking SARM1 to PARP1-dependent parthanatos, another cell death pathway associated with metabolic dysfunction.^45^ However, the failure of parthanatos inhibitors to prevent hemin- or erastin-induced neuronal death argues against parthanatos as an intermediary in this setting.^9^ Instead, these observations suggest that distinct forms of cellular stress can converge on SARM1, positioning it as a shared metabolic effector of neuronal degeneration.

An intriguing finding in our study is the markedly greater protection afforded by SARM1 deletion against ICH in vivo versus against ferroptotic stimuli in cultured neurons. This discrepancy may reflect the influence of the tissue microenvironment on the recruitment of SARM1-dependent degeneration. For instance, oxygen tension is much higher in vitro,^46^ shaping ferroptotic susceptibility through both lipid oxidation chemistry and oxygen-dependent enzymes, including PHD1 and KDM6A. Indeed, inhibition of PHD-dependent signaling protects against experimental ICH,^14^ while recent studies demonstrate that hypoxic inhibition of KDM6A suppresses ferroptosis by altering phospholipid metabolism.^47^ Alternatively, the profound protection observed in vivo may reflect interruption of secondary degenerative processes that amplify the consequences of the initial ferroptotic insult, including axonal degeneration and neuroinflammation.^42,48^ These possibilities raise the hypothesis that the contribution of SARM1 to ferroptotic injury is context-dependent, influenced by both oxygen-sensitive metabolic pathways and the multicellular environment of the injured brain.

How might SARM1-mediated NAD⁺ depletion amplify ferroptosis? Beyond impairing mitochondrial function, SARM1 activation disrupts glycolysis and cytosolic metabolism, potentially limiting NADPH production through the pentose phosphate pathway.^49^ Because NADPH is required to regenerate reduced glutathione (GSH) from oxidized glutathione disulfide (GSSG), its depletion could compromise GPX4-dependent detoxification of lipid peroxides.^36,42^ Supporting this mechanism, SARM1 activation in *Nmnat2* conditional knockout mice increases cortical NADP⁺/NADPH and GSSG/GSH ratios, abnormalities reversed by complete, but not partial, SARM1 deletion.^50^ Therefore, preservation of NAD⁺ by SARM1 deletion or inhibition appears to sustain glutathione recycling, providing a metabolic mechanism through which SARM1 inhibition attenuates ferroptotic neuronal death. Consistent with enhanced antioxidant defenses, we observed that SARM1 knockout mice also exhibit increased expression of genes associated with the NRF2-regulated anti-ferroptotic response following stroke, indicating that SARM1 loss and maintenance of NAD^+^ availability reinforce both immediate glutathione recycling and transcriptional antioxidant defences.

Collectively, our findings raise a promising new therapeutic strategy for ICH, which affects nearly 3.5 million people worldwide annually^51^ and remains without effective neuroprotective treatments. SARM1 inhibitors have already entered clinical testing for chemotherapy-induced neuropathy, and our results demonstrate that prototype inhibitors attenuate ferroptotic neuronal death in vitro. Given their partial protection, combining SARM1 inhibitors with canonical ferroptosis inhibitors may provide complementary protection against distinct mechanisms of neuronal injury, potentially reducing mortality and long-term disability following ICH and other forms of CNS injury.

## Methods

### Ethics Approval and Experimental Subjects

All experimental procedures involving animals were approved by the Institutional Animal Care and Use Committee at Weill Cornell Medicine (AUP #0707-633A) and conducted in accordance with the National Institutes of Health *Guide for the Care and Use of Laboratory Animals* and ARRIVE guidelines.^52,53^ Mice were generated through in-house breeding colonies established from commercial stock. C57BL/6J wild-type (WT) control mice (RRID:IMSR_JAX:000664) and homozygous Sarm1 knockout mice (*Sarm1^-/-^,* RRID:IMSR_JAX:018069)^54^ were purchased from The Jackson Laboratory and maintained via homozygous breeding pairs. Mice were maintained in a conventional facility (Burke Neurological Institute), housed at 68−72°F and 30-70% humidity, under 12/12 h light/dark cycle, with *ad libitum* access to food (PicoLab Rodent diet 5053, LabDiet) and water.

### Experimental Allocation, Exclusions, & Mortality

Of the 149 mice used in this study, 112 (n = 57 WT, n = 55 *Sarm1^-/-^;* both sexes, 10-16 weeks old, 15-30 g) were randomized (random.org) to in vivo experiments. For the short-term collagenase histology experiment (Fig. 1), *n* = 7 WT and *n* = 7 *Sarm1^-/-^* mice were used, with no exclusions. Two additional WT mice were used for qualitative evaluation of early axonal pathology 24 hours following ICH via iDISCO tissue clearing (Extended Data Figure 1). For the long-term collagenase ICH behavioral experiment (Fig. 1), 26 *Sarm1^-/-^* and 28 WT mice were allocated to sham (*n* = 10/genotype) or ICH (*n* = 16 *Sarm1^-/-^, n* = 18 WT), with larger sample assigned ICH groups to offset mortality. Excluding 11 deaths (*n* = 5 *Sarm1^-/-^, n* = 6 WT) yielded a final sample size of *n* = 11 *Sarm1^-/-^* and *n* = 12 WT in ICH groups. For the autologous blood ICH experiment (Fig. 2), 12 *Sarm1^-/-^* and 12 WT mice underwent ICH. One WT animal died, leaving *n* = 12 *Sarm1^-/-^* and *n* = 11 WT for behavior; excluding one mouse/genotype for histological artifact left *n* = 11 *Sarm1^-/-^* and *n* = 10 WT for hematoma volume and quantitative neurofilament analysis, and excluding one *Sarm1^-/-^* mouse for tissue loss during processing left *n* = 10/genotype for Fluoro-Jade C staining. For RT-qPCR (Fig. 5), 10 WT and 10 *Sarm1^-/-^* mice were allocated to naïve (*n* = 6/genotype) or collagenase ICH (*n* = 4/genotype) groups, with no exclusions. Finally, the remaining 35 timed-pregnant females (n = 22 WT, n = 13 *Sarm1^-/-^;* 8-15 weeks old) were used to generate primary in vitro cultures, with no exclusions.

### Intracerebral Hemorrhage Models

Under isoflurane anesthesia (3-4% induction, 1.5-2% maintenance), mice were balanced in a stereotaxic frame, with temperature maintained via homeothermic blanket (Harvard Apparatus). Following a local analgesic dose of bupivacaine (0.05mL), a midline incision was made, a micro-burr hole was drilled, and 1 μL of collagenase (0.075 U, type IV-S; #C5138, Sigma) was infused into the right striatum at a flow rate of 0.120 μl/min via Hamilton syringe and Nanomite syringe pump (Harvard Apparatus) at the following coordinates relative to bregma: +0.6 mm AP, −2.0 mm ML, −4.0 mm DV from skull surface. Sham controls received a 1 μL infusion of saline. For the autologous blood ICH model, non-heparinized autologous whole blood was collected immediately prior to injection via submandibular vein lancet (Goldenrod; 5mm). Using the same stereotaxic delivery system and coordinates, 10 μL of autologous whole blood (non-heparinized) was infused into the striatum at a rate of 1 μL/min. The needle was left in place for 10 minutes following infusion and withdrawn at a rate of 1 mm/min. Post-operative management included a single subcutaneous injection of extended-release buprenorphine (Ethiqa XR, 3.25 mg/kg) for analgesia and 1.0 mL of warm, sterile saline administered subcutaneously for rehydration. Animals were allowed to recover on a 37°C warming pad for at least 1 h until fully mobile before returning to their home cages, where softened chow was provided ad libitum. To evaluate neurological deficits, the pole task, adhesive tape task, corner turn task, and neurological deficit scale were conducted as previously described.^13–15,55^ All surgeries and behaviour assessment were conducted by an experimenter blinded to mouse genotype.

### Hematoma Volume Quantification

For histological hematoma volume assessment, mice were anesthetized with sodium pentobarbital (90 mg/kg) and transcardially perfused with 20 mL of ice-cold PBS followed by 20 mL of 4% paraformaldehyde (PFA). Brains were post-fixed overnight in 4% PFA at 4°C, cryoprotected in 30% sucrose in PBS for 48-72 h, embedded in OCT compound, frozen on dry ice, and stored at −80°C until sectioning. Serial 40 μm coronal cryosections were collected; every fifth section (200 μm interval) was mounted onto SuperFrost Gold Plus slides (Fisherbrand). For the autologous whole blood experiment, three parallel series were collected at the same interval and stored free-floating in PBS with 0.01% sodium azide at 4°C. One set was mounted and stained with cresyl violet to help delineate remaining 72 h hematoma boundaries. Hematoma volume was quantified morphometrically by a blinded experimenter using Cavalieri’s principle as previously described.^13^

### Tissue Clearing

Mice were anesthetized and perfused as described above. Brain tissue was removed, post-fixed overnight (4% PFA, 4°C), and sectioned coronally at 200 μm. Brain tissue clearing and immunolabeling were then performed according to published CUBIC or iDISCO protocols.^56,57^ Both CUBIC-cleared and iDISCO-cleared tissue were labeled using mouse anti-neurofilament-M (1:500; #N5264, Sigma) and goat anti-mouse AlexaFluor 488 (1:200; #A32723 Invitrogen). Confocal images were acquired on a Nikon A1R (NIS-Elements AR v6.10.02) at 20x (coronal overviews) and 40x/1.3 NA oil (perihematomal striatal Z-stacks: 110 µm depth, 157 slices, ∼0.7 μm step) and rendered as maximum intensity projections for qualitative analysis.

### Quantitative Neurofilament Immunohistochemistry

Free-floating sections from a sex-balanced autologous whole-blood ICH subset (n = 6 WT, n = 6 *Sarm1^-/-^*) were PBS-washed (3 x 5 min, RT) and blocked (30 min, RT) in PBS with 0.3% Triton X-100 and 3% normal donkey serum. Sections were incubated overnight (12–16 h, 4°C) with goat anti-NF-H (1:2500; #PA5-143591, Invitrogen) in antibody buffer (0.3% Triton X-100, 1% normal donkey serum in PBS), washed (PBS: 2 x 30 s, 1 x 10 min), and incubated with donkey anti-goat AlexaFluor 594 (1:1000; #A-11058, Invitrogen; 1 h, RT in the dark). After final PBS washes (2 x 3 s, 1 x 15 min), sections were mounted on super-charged slides, coverslipped with Fluoromount-G + DAPI (#00-4959-52, Invitrogen), and sealed with nail polish. At three coronal levels (+0.98, +0.05, −1.06 mm to bregma), three ipsilateral perihematomal striatal ROIs (lateral, inferior, medial) and matched contralateral ROIs were imaged on a Nikon A1R confocal microscope under fixed settings (60x/1.40 NA oil; 21.75 µm depth; 29 slices; 0.75 μm step). In ImageJ/Fiji, duplicate maximum intensity projections were Gaussian-smoothed (σ = 1), converted to 8-bit, and auto-thresholded via Phansalkar to create binary masks applied to unadjusted projections. Percent area fraction (% Area = Mask Area / Frame Area × 100) was measured, and neurofilament preservation was calculated as the mean ipsilateral-to-contralateral % Area ratio across ROIs.

### Fluoro-Jade C Staining & Analysis

To assess peri-hematomal cell death in the autologous blood ICH experiment (Fig. 2), sections collected at a 200 μm sampling interval were mounted directly onto charged slides as above, dried at 50–60°C, and stained with Fluoro-Jade C (FJC) and DAPI (Biosensis, #TR-100-FJ). Following the manufacturer’s protocol, sections were permeabilized in basic ethanol, quenched with potassium permanganate, incubated in FJC/DAPI solution (5 min), cleared in xylene, and coverslipped with DPX (#06522, Sigma). For quantification, fields were imaged at 40× (FITC/DAPI filters) using a Nikon Eclipse TS100 microscope (Nikon Instruments) equipped with a Nikon DS-L3. Three ipsilateral striatal ROIs (lateral, inferior, and medial to the hematoma) were sampled across three coronal sections (the section with the largest hematoma area, and the immediately adjacent anterior and posterior section in the series), as previously.^58^ FJC-positive neurons were counted in each ROI, and values were averaged across all sampled fields to determine the mean FJC-positive neurons per ROI for each animal. Representative maximum intensity projections were acquired using a Nikon A1R confocal microscope with 10x (0.45 NA, 1.72 µm/pixel) and 20x (0.75 NA, 0.86 µm/pixel) objective lenses (489 nm excitation; 525/50 nm emission bandpass).

### Quantitative Real-Time PCR

Quantitative real-time polymerase chain reaction (RT-qPCR) was carried out as previously.^13,55^ Cortical brain tissue samples were extracted from WT and *Sarm1^-/-^* animals, with a subset collected in either naïve animals, or 24 hours following collagenase ICH. Total RNA was extracted from tissue samples using the NucleoSpin RNA II kit (#740955; Clontech) according to the manufacturer’s protocol. Target gene expression was quantified using FAM-labelled gene expression assays in duplex reactions, with Taqman probes for Nfe2l2 (#Mm00477784_m1; Thermofisher), Gclc (#Mm00802658_m1; Thermofisher), Nqo1 (#Mm01253561_m1; Thermofisher), Atf4 (#Mm00515324_m1; Thermofisher), and Chac1 (#Mm00509926_m1; Thermofisher) multiplexed against a VIC-labelled β-actin internal reference probe (Mouse ACTB Endogenous Control; #4352341E; Applied Biosystems). One-step RT-qPCR was conducted using the TaqMan RNA-to-Ct 1-Step Kit (#4392938, Applied Biosystems), analyzed on a 7500 Real-Time PCR System (Applied Biosystems) following the manufacturer’s protocol. Relative gene expression changes were quantified using the 2^−ΔΔCt^ method, with average values for each biological replicate calculated from technical replicates collected in duplicate.

### Transcriptomic Analysis

Raw transcript-level counts from cortical neurons isolated and sorted 7 days following focal ischemia within subcortical white matter (GSE280862)^41^ were processed using Python (v3.10.15). Transcripts were mapped to official gene symbols using reference tracks from the UCSC Genome Browser database^59^ (GRCm37/mm9 assembly), and isoform abundances were collapsed to single gene nodes via summation. Differential gene expression between *Sarm1*^⁻/⁻^ (n=7) and WT (n=8) mice was analyzed using pyDEseq2 (v0.5.2),^60^ with statistical contrasts evaluated using a two-tailed Wald test. Raw p-values were corrected using the Benjamini-Hochberg false discovery rate (FDR) procedure. The threshold for significance was *p*_adj_<0.05; both the nominal p-value and *p*_adj_-values are denoted on the volcano plot (Fig. 5a, right), where the nominal p-value is indicated by a dotted blue line, while points are colour-coded by their adjusted significance (*p*_adj_<0.05) and FerrDb annotation (significant FerrDb genes = blue, non-significant FerrDb genes = green; significant non-FerrDb genes = dark grey, non-significant non-FerrDb genes = light grey).

To evaluate targeted mechanisms, significantly altered features were filtered against curated ferroptosis “Driver,” “Marker,” and “Suppressor” gene sets from the FerrDb V2 database^43^ and visualized via heatmap expressing *Sarm1*^⁻/⁻^ relative to WT. To illustrate the distribution of FerrDb genes against the global distribution of differentially expressed features, a volcano plot (log2FC vs.−log_10_*P*adj.) was generated, mapping the targeted FerrDb gene sets in color against the grey background genome.

Pre-ranked gene set enrichment analysis (GSEA) was then conducted using the GSEApy package (v1.1.10),^61^ using the Wald statistics from the PyDESeq2 differential expression analysis as a ranking metric. Enrichment was evaluated against a priori target gene sets sourced from FerrDb, as well as targeted panels from the Molecular Signatures Database^62,63^ (MSigDB; specifically, the ‘ATF4 Reactome’, ‘Selenium Metabolism and Selenoproteins’, and ‘Nrf2 Pathway’). Running enrichment scores were visualized as mountain plots, illustrating the distribution of pathway hits across the ranked transcriptome. Raw count matrices for the leading-edge gene subsets were log2-transformed and converted to z-scores to standardize relative variation. These scaled expression profiles were subsequently sorted by genotype and visualized via bidirectional heatmaps. Statistical significance of pathway enrichment was assessed using GSEA-calculated nominal p-values and normalized enrichment scores (NES).

To evaluate the transcriptional regulatory networks associated with both the FerrDb differentially expressed genes and the GSEA leading-edge targets, query lists were analyzed using ChIP-X Enrichment Analysis 3 (ChEA3; https://maayanlab.cloud/chea3/).^44^ The top 10 transcription factors regulating each respective gene list were identified and plotted to visualize both their integrated mean rank score and the number of overlapping genes within the target datasets.

### Primary Neuronal Cultures

Mouse primary cortical neurons were cultured as previously described.^64^ In short, neurons were isolated from either WT or *Sarm1^-/-^* mouse embryos (E16, mixed sexes) using papain digestion and plated in 96-well plates coated with poly-d-lysine (#P6407, Sigma) at a density of 1 x 10^5^ neurons per well. Neurons were maintained at 37°C in 85% humidity and 5% CO₂ in MEM+GlutaMAX media (#41090036; Gibco) supplemented with 10% fetal bovine serum (#16140071; Gibco) 5% horse serum (#26050088; Gibco), and 1% penicillin-streptomycin (#15140163; Gibco).

### In vitro Models of Ferroptosis

At 24 hours post-plating, treatments were administered via a half-media exchange, where 50% of the conditioned media was removed from each well and replaced with fresh media containing the respective compounds at twice (2x) their final desired concentration. Ferroptosis was induced using indicated concentrations of either hemin (1-100 µM; #H9039, Sigma) or erastin (1-15 µM; #329600, Sigma).

To assess ferroptosis rescue and mechanistic pathways, select wells were co-treated with the canonical ferroptosis inhibitors N-acetylcysteine (NAC; 1 µM-1 mM; #A7250, Sigma) or ferrostatin-1 (0.1-10 µM; #HY-100579, MCE). The role of SARM1 in ferroptotic cell death was probed using the SARM1 inhibitor DSRM-3716 (1-300 µM; #SML3623, Sigma). Additionally, to evaluate the effect of blocking NAD⁺ salvage, cultures were treated with the NAMPT inhibitor FK866 (0.01-10 µM; #481908, Sigma) in the presence or absence of ferroptosis inducers. Control wells for all experiments included a media-only vehicle and a DMSO vehicle matched to the highest final solvent concentration used per plate (≤0.1% final DMSO). Plates were assayed following 4, 8, or 24 hours of treatment exposure.

### In vitro SARM1 Activation

To directly activate SARM1, WT primary cortical neurons were treated with Vacor (5-100 µM; #DC32456, DC Chemicals) via the half-media exchange method described above. To verify SARM1 dependence, Vacor-induced toxicity was rescued by co-treating cultures with the SARM1 inhibitor DSRM-3716 (30–100 µM). To assess whether canonical ferroptosis inhibitors confer cross-protection against sarmoptosis, select Vacor-treated wells were co-treated with NAC (1 µM-1 mM) or ferrostatin-1 (0.1-10 µM). Vehicle controls were matched to the highest final DMSO concentration used in Vacor dose-response experiments (≤0.1% final DMSO). Plates were assayed following 24 hours of treatment exposure.

### Cell Viability

Cell viability was assessed via MTT assay (#G4000, Promega). Post-treatment, culture media was replaced with 100 μL of pre-warmed MTT working solution (15 μL of 5 mg/mL MTT per 100 μL media) and incubated at 37 °C for 2 h. Formazan was solubilized with 100 μL/well of Permeabilization/Stop Solution (#G4101, Promega) under agitation for 1 h at RT in the dark. Absorbance was measured at 570 nm (650 nm reference) using a SpectraMax i3x reader with SoftMax Pro (Molecular Devices), and background-corrected values were normalized to vehicle controls. MTT results were validated via live/dead staining. Treated cells in 96-well plates were washed with DPBS containing Ca²⁺ and Mg²⁺ (#D8662; Sigma) and incubated with 100 µL of staining solution (3 µL Calcein-AM and 5 µL EthD-1 in 4 mL DPBS) for 5 min at RT in the dark, then imaged on a Nikon Eclipse TS100 microscope equipped with a Nikon DS-L3.

### NAD^+^ Luciferase Assay

Intracellular NAD^+^ levels were quantified using the NAD/NADH-Glo Assay (#G9072, Promega) as per the manufacturer’s protocol. Briefly, following experimental treatments, cell lysates were treated with 0.4 N HCl and heated at 60 °C for 15 min to selectively degrade NADH while preserving NAD^+^. Samples were then neutralized with Trizma base. An equal volume of freshly prepared NAD/NADH-Glo Detection Reagent was added to each well, and the plate was incubated for 30 min at room temperature in the dark. Luminescence was measured using a SpectraMax i3x Multi-Mode Microplate Reader. NAD^+^ concentrations were determined from an NAD^+^ standard curve and normalized to vehicle-treated control wells.

### GSH/GSSG Luciferase Assay

Intracellular total glutathione (GSH + GSSG) and oxidized glutathione (GSSG) levels were quantified in primary cultures using the GSH/GSSG-Glo Assay (#V6611, Promega) as per the manufacturer’s protocol. Duplicate sets of wells were processed in parallel: one set lysed with Total Glutathione Lysis Reagent to quantify total glutathione, and the second set lysed with Oxidized Glutathione Lysis Reagent (containing a thiol-blocking reagent) to selectively measure GSSG following reduction. Following the addition of Luciferin Generation and Luciferin Detection Reagents, luminescence was measured using a SpectraMax i3x Multi-Mode Microplate Reader. Absolute concentrations were determined by interpolation from a glutathione standard curve. Reduced glutathione (GSH) was calculated by subtracting GSSG from total glutathione, and the final GSSG/GSH ratio was determined for each experimental condition and normalized to vehicle-treated controls.

### C11-BODIPY Assay

Lipid peroxidation was assessed using the ratiometric fluorescent probe C11-BODIPY 581/591 (#D3861, Invitrogen). Following experimental treatments, culture medium was aspirated from primary cortical neurons in black-walled, clear-bottom 96-well plates, and cells were incubated with 100 μL/well of 10 μM C11-BODIPY in prewarmed medium for 30 min at 37 °C (5% CO₂). Fluorescence was measured on a SpectraMax i3x reader for the reduced (Ex/Em: 565/590 nm) and oxidized (Ex/Em: 485/530 nm) forms using 9 and 15 nm excitation and emission bandwidths, respectively. Relative lipid peroxidation was calculated as the oxidized-to-reduced fluorescence ratio and normalized to vehicle controls.

### Statistical Analysis

All quantitative data are presented as mean ± 95% confidence intervals, with individual data points representing independent biological replicates. Sample sizes are stated above, and in the respective figure legends and in figure timeline panels. For the in vivo collagenase ICH experiment, there were no directly comparable historical data for a priori power analysis; group sizes were based on historical variance and effect sizes from previous ICH studies.^8,13–15^ Specifically, group sizes were powered (80%; α=0.05) to detect a biologically meaningful ∼30% improvement in behavioral performance, assuming a historical standard deviation of ∼25%. For the autologous blood ICH experiment (Figure 2), group sizes were determined based on the anticipated effect size between WT and *Sarm1^-/-^* ICH groups on the corner turn task, given the early detection of behavioral phenotypes in this task with the collagenase model. An a priori power calculation established that n=10 per group would afford 95% power to detect the day 3 effect size (α=0.05). Sample sizes were increased to n=12 per group to account for potential mortality or exclusion.

For comparisons between two independent experimental groups (e.g., WT versus *Sarm1^-/-^* mice), analyses were conducted using an unpaired Welch’s t-test or non-parametric Mann-Whitney test, as appropriate based on data type and distribution. Longitudinal behavioral and functional assessments across multiple time points were evaluated using repeated-measures two-way analysis of variance (ANOVA) followed by Tukey’s post-hoc test for multiple comparisons, or via multiple Mann-Whitney tests where appropriate. For in vitro experiments involving multi-factorial treatments (genotype x treatment or time), data were analyzed using two-way ANOVA followed by Sidak’s multiple comparisons test. Comparisons restricted to WT cultures with multiple pharmacological treatments were conducted using one-way ANOVA followed by Dunnett’s multiple comparisons test. Dose-response relationships were evaluated using non-linear regression with a variable slope model, and best-of-fit parameters were compared across experimental datasets using the extra sum-of-squares F test.

Statistical significance was established at *p*<0.05, with specific threshold levels and main effects denoted in each figure legend. All statistical tests were performed using GraphPad Prism (v.11.1.0). Bioinformatic analyses were conducted using Python (v.3.13.5).

## Data Availability

Software packages used in bioinformatic analyses are listed above; there were no novel software pipelines developed for this study. The bulk RNA-seq dataset analyzed in this study is available in the GEO repository (GSE280862). All other data and statistics supporting the findings of this study are available within the paper and its source files.

## Figure Illustrations

Schematic diagrams were created in Adobe Illustrator (v.30.8.2), using elements adapted from the NIAID NIH BioArt Source (bioart.niaid.nih.gov//bioart/197; bioart.niaid.nih.gov//bioart/171; bioart.niaid.nih.gov//bioart/372; bioart.niaid.nih.gov//bioart/588; bioart.niaid.nih.gov//bioart/7). All graphs were generated using Graphpad Prism, and figures were arranged using Adobe Illustrator.

## Acknowledgements

We thank Dr. Aaron DiAntonio for his valuable input regarding this work, and Thomas Kluz for his technical assistance with data collection.

## Author Contributions

A.C.J.K., Y.C., and R.R.R were involved in conceptualization. A.C.J.K., Y.C., P.M., M.S., and E.I. were involved in data collection and experimental design. J.A. provided input on methodology and experimental design. A.C.J.K., V.S. and R.K. were involved in formal analysis. B.T., J.A., Y.K., J.D.H., and D.H.G. provided resources. R.R.R., Y.C., and A.C.J.K. were involved in funding acquisition. C.E.B. and R.R.R. provided resources and supervisory support. A.C.J.K. wrote the original draft and created figures, with review and editing by R.R.R. and A.C.J.K. All authors reviewed and approved the final draft prior to submission.

---

**Extended Data Fig. 1:**
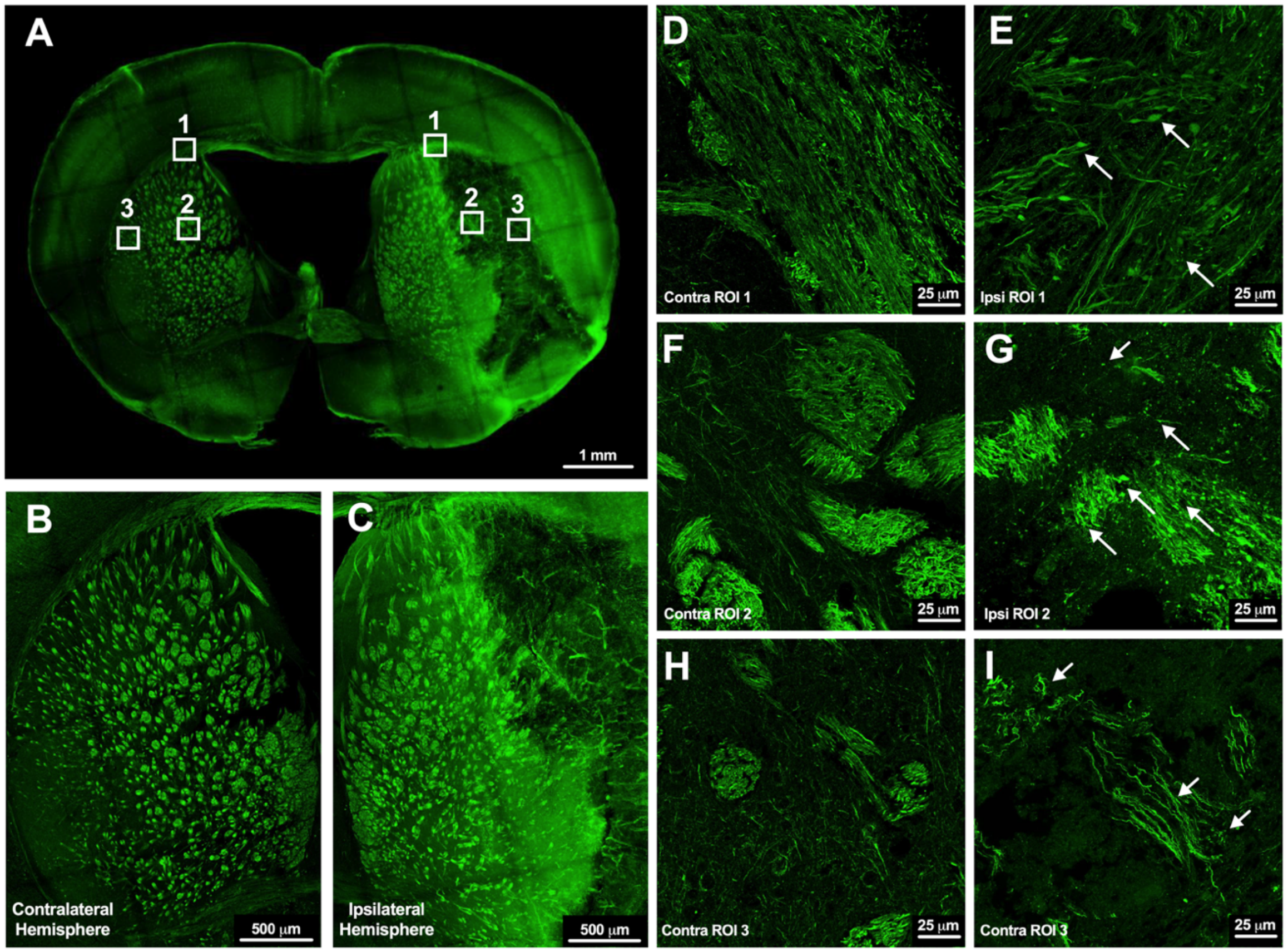
Hallmark signs of axonal pathology 24 h after striatal collagenase intracerebral hemorrhage in iDISCO-cleared tissue. **a**, Representative coronal section indicating regions of interest (ROIs) in each hemisphere, including corpus callosum (ROI1), and perihematomal regions (ROI2, ROI3). **b, c,** Representative images of the contralateral (**b**) and ipsilateral (**c**) striatum. **d, e,** Contralateral (**d**) and ipsilateral (**e**) corpus callosum (ROI1; 60x magnification). White arrows in (**e**) indicate axonal beading, indicative of early axonal degeneration. **f, g,** Contralateral (**f**) and ipsilateral (**g**) medial perihematomal region (ROI2). White arrows in (**g**) indicate instances of axonal beading and fragmentation in striatal white matter and internal capsule. **h, i,** Contralateral (**h**) and ipsilateral (**i**) lateral perihematomal region (ROI3). White arrows (**i**) indicate loss of organization in striatal external capsule white matter tracts, including neurofilament disorganization, beading, and fragmentation. All confocal images were generated as maximum-intensity projections following tissue clearing and immunostaining with neurofilament medium chain (NF-M).

**Extended Data Fig. 2:**
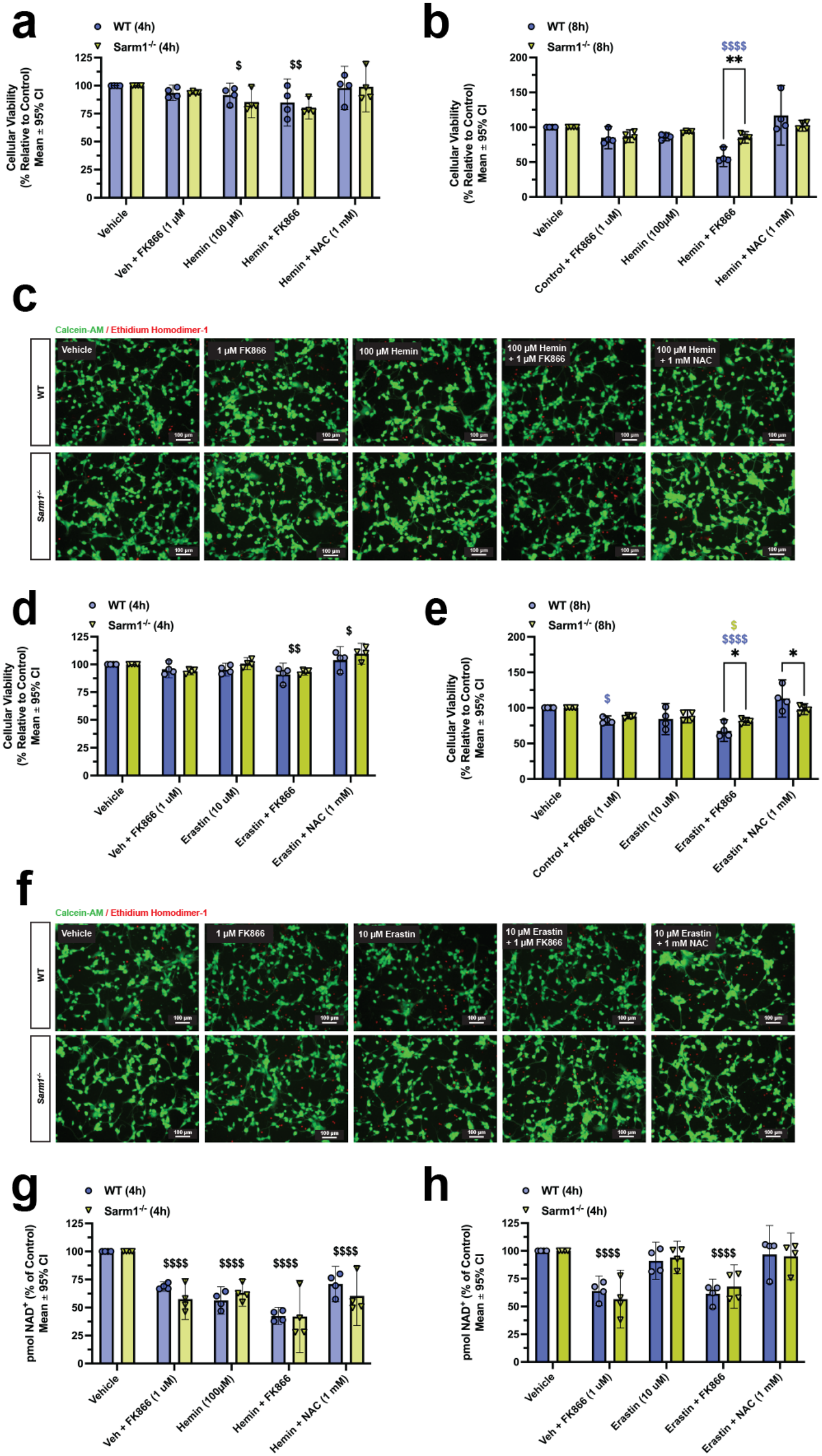
Full experimental plate layout and associated assays for Fig. 4a, including cell viability, live-dead staining, and NAD+ measurements. a, b Cell viability (MTT) in WT (n = 4) versus *Sarm1^-/-^* (n = 4) cultures treated with hemin (± FK866, N-Acetylcysteine [NAC], or FK866 alone) after 4 hours (a) and 8 hours (b). b, Corresponding representative live-dead images. d, e, Cell viability (MTT) in WT (n = 4) versus *Sarm1^-/-^* (n = 4) cultures treated with erastin (± FK866, NAC, or FK866 alone) after 4 hours (d) and 8 hours (e). f, Corresponding representative live-dead images. g, h, NAD^+^ levels following 4 hours of treatment with hemin (± FK866, NAC, or FK866 alone; g), or erastin (± FK866, NAC, or FK866 alone; h). All plots are visualized as mean ± 95% confidence interval; scatter dot plots depict individual biological replicates, each conducted in triplicate. Statistical significance was determined by two-way ANOVA with Sidak’s test. Significance is denoted as follows: $ denotes treatment vs. vehicle across genotypes (black), in WT (blue) alone, or in *Sarm1^-/-^* (green) alone ($*p*<0.05, $$*p<*0.01, $$$$*p*<0.0001); * denotes within-treatment genotype differences (\**p*< 0.05, \*\*\**p*< 0.001).

**Extended Data Fig. 3:**
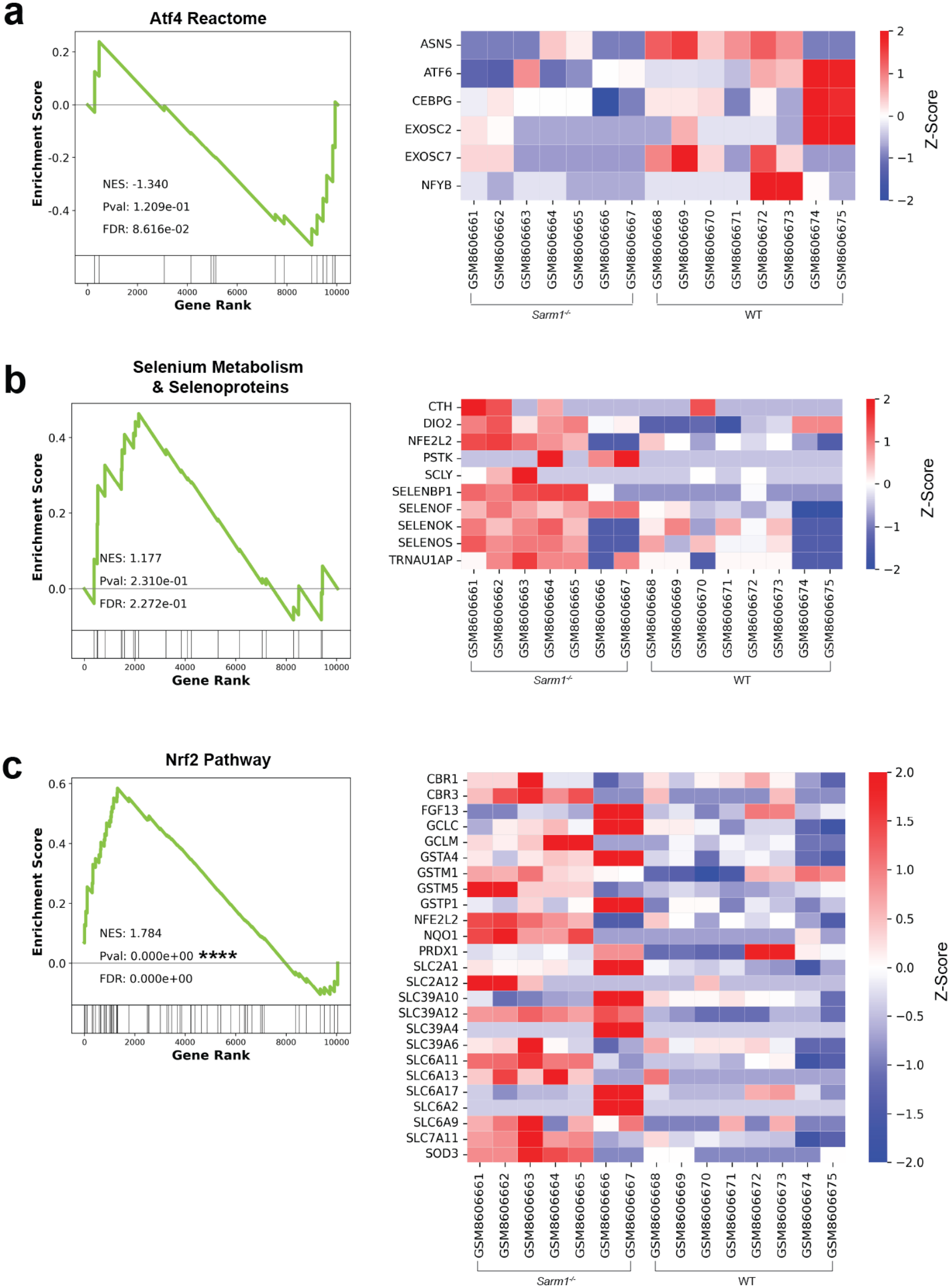
*Sarm1* deficiency is associated with a selective enrichment of Nrf2-associated genes, but not ATF4 or selenium metabolism. a-c, Extended data for Fig. 5. Pre-ranked gene set enrichment analysis (GSEA; using GSEApy, ranked descending by Wald statistic) showing mountain plots (left) and heatmaps of associated leading-edge genes (expressed as z-scores; right) for the ‘ATF4 Reactome’(a), ‘Selenium Metabolism and Selenoproteins’ (b), and ‘Nrf2 Pathway’ (c) gene sets from MSigDB. Significant enrichment was observed for the Nrf2 pathway (\*\*\*\**p* < 0.0001), but not for Atf4 or selenium metabolism. Data are from cortical neurons isolated from *Sarm1^-/-^* (n = 7) versus WT (n = 8) mice following subcortical ischemic stroke (GSE280862).

**Extended Data Fig. 4:**
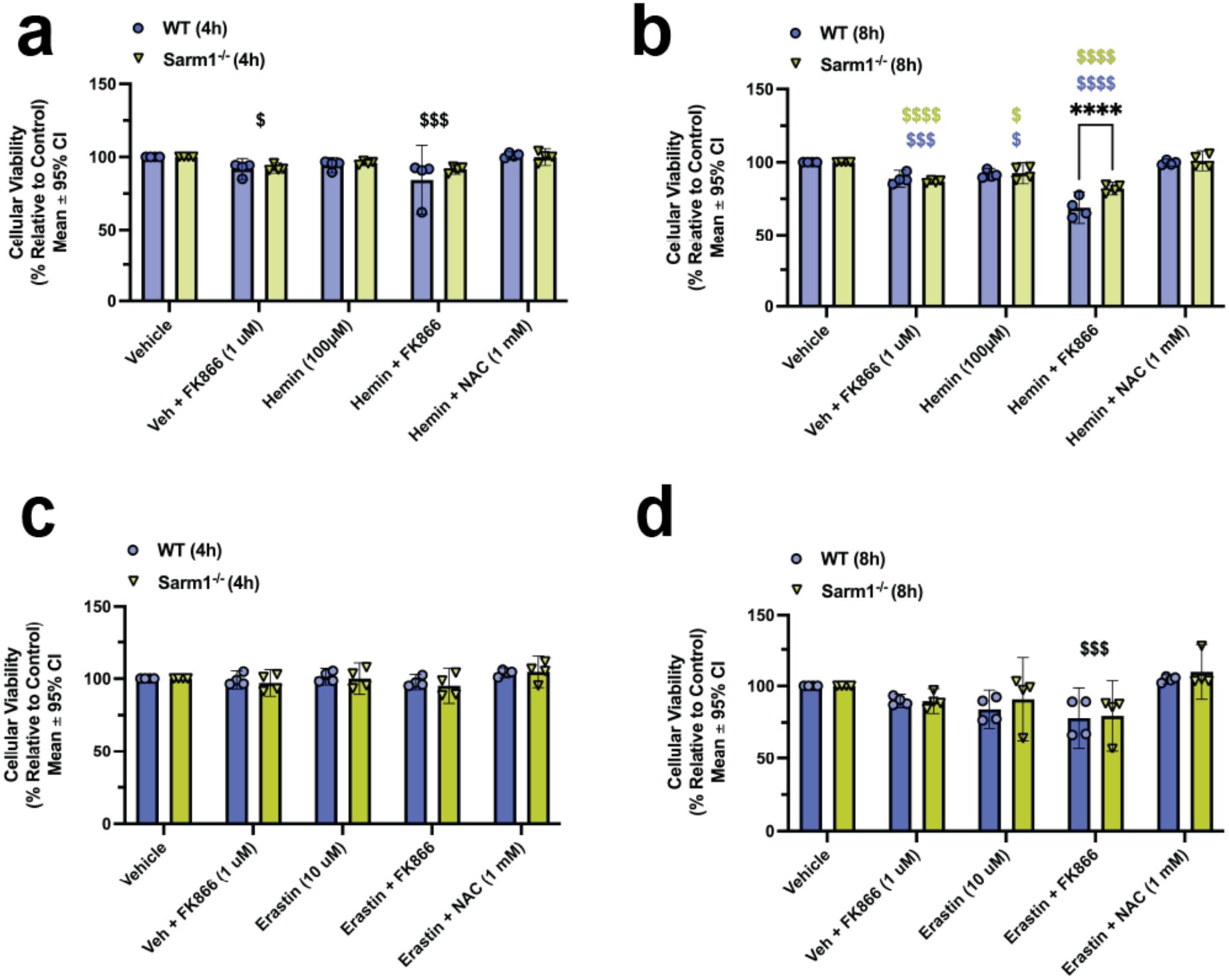
Cell viability over time across full experimental plate layout for Fig. 6b. **a, b** Cell viability (MTT) in WT (n = 4) versus *Sarm1^-/-^* (n = 4) cultures treated with hemin (± FK866, N-Acetylcysteine [NAC], or FK866 alone) after 4 hours (**a**) and 8 hours (**b**). **c, d,** Cell viability (MTT) in WT (n = 4) versus *Sarm1^-/-^* (n = 4) cultures treated with erastin (± FK866, NAC, or FK866 alone) after 4 hours (**c**) and 8 hours (**d**). All plots are visualized as mean ± 95% confidence interval; scatter dot plots depict individual biological replicates, each conducted in triplicate. Statistical significance was determined by two-way ANOVA with Sidak’s test. Significance is denoted as follows: $ denotes treatment vs. vehicle across genotypes (black), in WT (blue) alone, or in *Sarm1^-/-^*(green) alone ($*p*<0.05, $$$*p<*0.001, $$$$*p*<0.0001); * denotes within-treatment genotype differences (\*\*\*\**p*< 0.0001).

**Extended Data Fig. 5:**
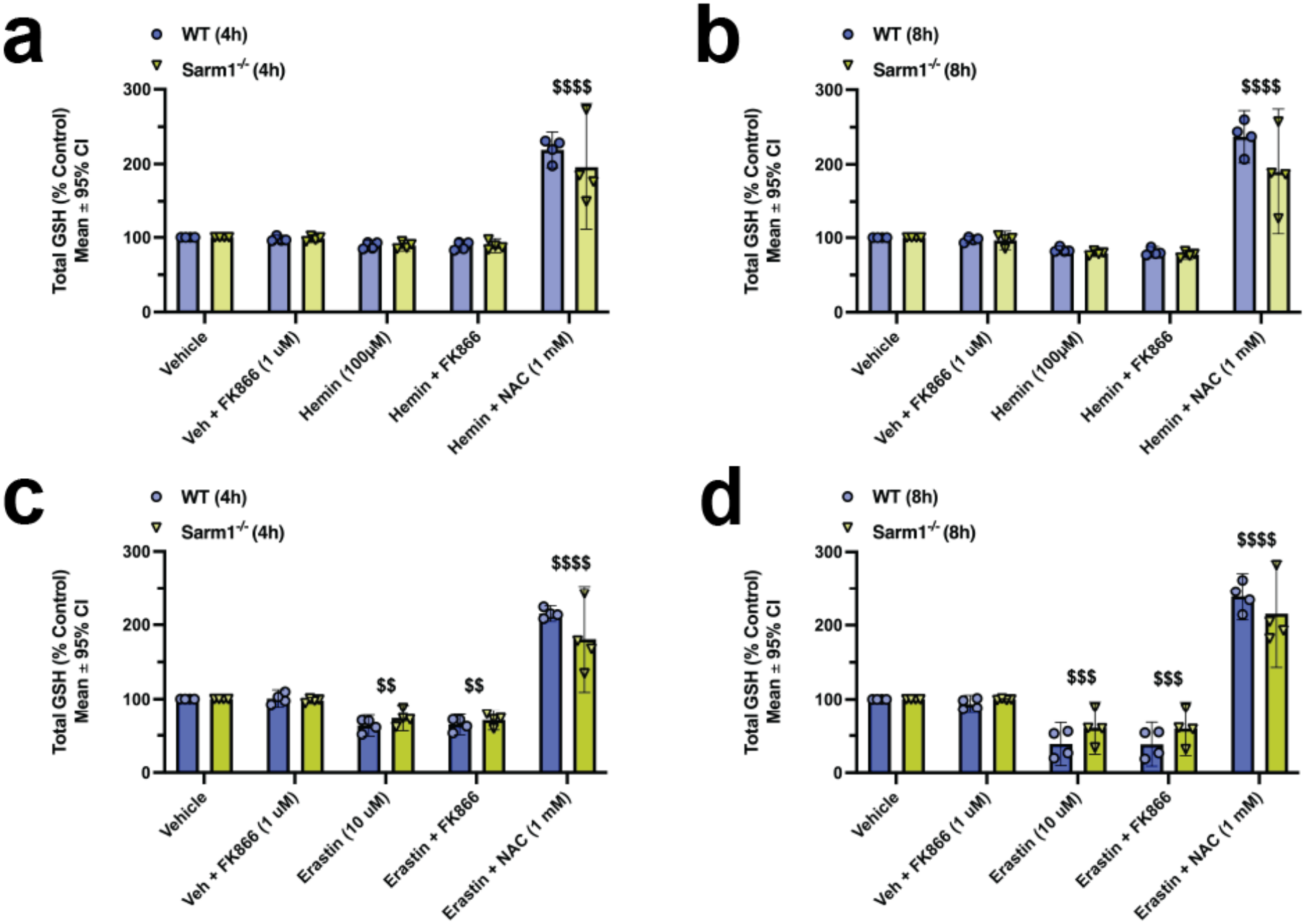
When normalized to vehicle, Sarm1 deficient and wild-type primary neurons exhibit comparable changes in total glutathione (GSH) content over time in response to ferroptotic stimuli. a, b, Extended data for Fig. 6b. Total GSH content normalized to vehicle control in WT (n = 4) versus *Sarm1^-/-^* (n = 4) cultures treated with hemin (± FK866, N-Acetylcysteine [NAC], or FK866 alone) after 4 hours (a) and 8 hours (b). c, d, Total GSH content normalized to vehicle control in WT (n = 4) versus *Sarm1^-/-^* (n = 4) cultures treated with erastin (± FK866, NAC, or FK866 alone) after 4 hours (c) and 8 hours (d). All plots are visualized as mean ± 95% confidence interval; scatter dot plots depict individual biological replicates, each conducted in triplicate. Statistical significance was determined by two-way ANOVA with Sidak’s test. Significance is denoted as follows: $ denotes treatment vs. vehicle across genotypes ($$*p*<0.01, $$$*p<*0.001, $$$$*p*<0.0001).

